# The 3′ *Igh* Regulatory Region Interacts with the V(D)J Exon to Control Somatic Hypermutation *in cis*

**DOI:** 10.64898/2026.12.01.770512

**Authors:** Kai Xu, Yuxiang Zhang, Lijuan Zhao, Xuefei Zhang, Chong Wang, Huan Chen, Aimee Chapdelaine-Williams, Caroline Pamplona, Barbara de Oliveira, Adam Yongxin Ye, Jianqiao Hu, Taimor Williams, Xin Lin, Fei-Long Meng, Frederick W. Alt

## Abstract

In germinal center (GC) B cells, activation-induced cytidine deaminase (AID) initiates somatic hypermutation (SHM) of B cell receptor (BCR) immunoglobulin heavy chain locus (Igh) variable region exons for BCR affinity maturation. In activated B cells, AID initiates DNA double-strand breaks into pairs of Igh switch (S) regions downstream of the V(D)J exon to initiate class switch recombination (CSR). How AID separately initiates these two processes in different, closely-linked Igh sequences has been a mystery. Both SHM and CSR employ the 3′Igh regulatory region (3′RR) super-enhancer at the downstream end of Igh. CSR occurs in a CSR-center (CSR-C) assembled by loop extrusion-mediated juxtaposition of the donor Sμ with a downstream acceptor S region and the 3′RR. We proposed that SHM occurs in a SHM-center (SHM-C), in which loop extrusion brings the 3′RR directly to the V(D)J exon. Here we confirm 3 SHM-C model postulates. First, in two internally controlled in vivo mouse GC B cell SHM “passenger” allele systems, we find 3′RR deletion ablates SHM in cis. Second, we find GC B cells, unlike CSR-activated B cells, lack un-switched S region transcription that would impede loop extrusion between the V(D)J exon and 3′RR. Third, our high-resolution chromatin interaction analyses reveal that the 3′RR is juxtaposed to V(D)J exons in GC B cells in the absence of CSR-specific interactions with intervening S regions. Our findings suggest that loop extrusion assembles both the CSR-C and SHM-C by juxtaposing their targets to the 3′RR, and that differing extrusion impediments may underlie their distinct compositions.

**SIGNIFICANCE STATEMENT:** In immune responses, antibody variable region exons are diversified in germinal center (GC) B cells by activation-induced cytidine deaminase (AID)-initiated somatic hypermutation (SHM). SHM also requires the activity of the 3′ Igh regulatory region (3′RR) super-enhancer that lies far downstream of the V(D)J exon. By studying B cells in which the 3′RR is inactivated on one Igh allele, we find that the 3′RR promotes V(D)J exon SHM exclusively in cis, supporting a model in which the 3′RR and V(D)J exon are actively juxtaposed by chromatin loop extrusion in a SHM-center. Additional studies further support this model and provide insight into potential mechanisms that differentially regulate the two B cell AID-dependent processes of SHM and antibody heavy chain class switch recombination.

## INTRODUCTION

Antibodies are the secreted form of B cell antigen receptors (BCRs), which comprise a pair of immunoglobulin (Ig) heavy (IgH) and light (IgL) chains. Sets of exons encoding different IgH chain constant regions (C_H_s) determine the antibody class and its antigen elimination effector functions (1). The exons encoding variable regions of antibody BCR heavy and light chains are assembled during B lymphocyte development in the bone marrow from V, D (for IgH variable regions), and J gene segments by V(D)J recombination (2, 3). Assembled V(D)J exons have three complementarity-determining regions (CDRs), embedded within conserved framework regions, that provide principal antigen recognition components (4, 5). Two CDRs are encoded within germline V_H_ or VL sequences, whereas CDR3s are generated somatically during V(D)J joining and are highly diverse due to junctional diversification mechanisms (6, 7). IgH and IgL chains generated during early B cell development are expressed as a BCR on the surface of newly generated B lymphocytes, leading them to migrate to the periphery (8). The BCR repertoire expressed collectively by these “naive” primary peripheral B cells is immense due to combinatorial joining of gene segments and, particularly, due to V(D)J recombination junctional diversification (9–11). Through cognate antigen-dependent activation of their BCR, a given naive B cell can undergo additional genomic modifications. These modifications involve the related processes of IgH locus (*Igh*) heavy chain class switch recombination (CSR) (1, 6) and *Igh* and *IgL* variable region somatic hypermutation (SHM) (6).

*Igh* CSR in activated B cells involves changing the expressed Cμ exon to one better suited for pathogen elimination. Transcription through the V(D)J exon proceeds downstream through a set of exons that encode the initially expressed Cμ “constant” region specifying IgM BCRs/antibodies. *Igh* CSR is a deletional recombination mechanism that replaces Cμ exons with one of six downstream sets of exons that encode functionally different C_H_s with effector functions most suitable for pathogen elimination (1). Each of the C_H_s that undergo CSR is preceded by long repetitive S regions. CSR joins the upstream end of a DNA double-strand break (DSB) in the donor Cμ S region (Sμ) to a downstream DSB in an activated acceptor S region, resulting in a deletional joining process in which Cμ exons are replaced with those of the targeted downstream C_H_ exon (12). In contrast, SHM occurs upon migration of antigen-activated B cells into a lymphoid structure known as a germinal center (GC) (13, 14). In GC B cells, SHM introduces predominantly point mutations in the V(D)J exons to initiate a cellular selection process that leads to BCR/antibody affinity maturation (4, 15). Notably, both CSR and SHM are initiated by the activation-induced cytidine deaminase (AID) (16) that deaminates cytosine to uracil in target sequences in S regions or V(D)J exons (4, 6). Subsequently, co-opted DNA repair pathways convert the deamination lesions into DSBs in S regions or, predominantly, point mutations in V(D)J exons (4, 6, 15). In this regard, S regions are also highly enriched for the most robust, palindromic AGCT AID target motif relative to V(D)J exons (17–19), which may at least in part underlie their propensity to generate S region DSBs. Both CSR and SHM require ongoing transcription of their respective target sequences, consistent with the finding that transcription is required to target AID activity on its target DNA sequences (20–22).

CSR depends on the *Igh* 3′ regulatory region (3′RR) super-enhancer located at the very downstream end of the *Igh* (23, 24). The 3′RR comprises four transcriptional enhancers (HS3a, HS1,2, HS3b, and HS4) located roughly 200 kb downstream of the *Igh* V(D)J exon (24–27). The 3′RR is considered to be a master regulatory element for CSR by regulating transcription activity of germline promoters associated with non-translated “I-exons” that precede each S region (23–25, 28, 29). Different combinations of cytokines and activators turn on different I region promoters which then generate “germline” transcripts that target that S region for CSR (30–32). In this regard, homozygous deletion of the 3′RR nearly abrogates germline transcription, AID targeting, and CSR-related internal deletions to all S regions except donor Sμ (23–25). We previously showed that transcribed sequences spanning the upstream Iμ-Sμ region and the downstream 3′RR sequences act as dynamic, transcription-coupled loop extrusion impediments that lead to juxtaposition of these elements by cohesin-mediated loop extrusion to form a nascent CSR center (CSR-C) in naive primary B cells (33–36). We further found that cytokine/activator stimulation turns on I-region transcription from a targeted downstream promoter through its associated acceptor S region, allowing the targeted downstream S region to serve as a dynamic loop extrusion impediment, which leads to alignment of the targeted acceptor S region with the donor Sμ region in an active CSR-C (33, 35). Beyond transcription targeting AID activity to donor and acceptor S regions, it was recently shown that S region transcripts *per se* recruit AID into the CSR-C (37). Finally, within the CSR-C, cohesin-mediated loop extrusion is also implicated in properly aligning AID-initiated donor and acceptor S region DSBs for deletional CSR (33, 35).

In GC B cells, deletion of the 3′RR also essentially abrogates SHM in the 3′J_H_4 region, while also reducing peripheral BCR expression (25, 27). Thus, while providing a very important insight into potential roles of the 3′RR in SHM, these homozygous 3′RR deletion studies did not directly measure V(D)J exon SHM, and could not exclude potential confounding effects of reduced BCR expression and B cell numbers on GC SHM responses (25, 27). We previously developed an ES cell-based passenger allele approach to assay AID activity in GC B cells on fixed productive IgH V(D)J exons versus non-productive V(D)J exons with the same promoter (18). This approach exploited RAG2-deficient blastocyst complementation (RDBC) to rapidly generate chimeric mice in which mature B cells solely derive from the tested ES cells (38). These passenger studies demonstrated that the V(D)J exon location is “privileged” for SHM targeting in GC B cells, by showing that diverse sequences could function as robust SHM targets when inserted into the transcribed V(D)J passenger exon location (18).

By analogy to the CSR-C, we proposed that in GC B cells, chromatin loop extrusion could similarly juxtapose the 3′RR with the *Igh* V(D)J exon to establish a SHM center (“SHM-C”) that renders the V(D)J exon a privileged target for AID (33; see supplementary discussion), a proposal consistent with evidence that higher-order chromatin domains more broadly delineate susceptibility to SHM (39–41). Major corollaries of the SHM-C proposal were that the 3′RR should regulate SHM *in cis*, that the 3′RR should form a complex with the V(D)J exon in GC B cells, and that I-region-initiated transcription through acceptor S regions would likely be downregulated in GC versus CSR-C activated B cells (33; see supplementary discussion). Consistent with such a model, CSR can occur outside of GCs upon activation by antigen-dependent T cell-B cell interactions (42, 43), as well as in B cells activated by polyclonal activators such as bacterial lipopolysaccharide (LPS) (44). Moreover, CSR has been reported to occur predominantly prior to GC formation (45, 46). Finally, it is also notable that AID activity is largely directed to S regions during CSR in activated B cells, yet largely restricted from the adjacent V(D)J exons (6, 47). Here, we present studies aimed at directly testing three major postulates of the SHM-C model in mouse GC B cells. Specifically, we report that: (i) the 3′RR regulates V(D)J exon SHM exclusively *in cis*; (ii) I-region transcription is not observed in GC B cells; and (iii) in GC B cells, as in naive B cells, the 3′RR directly contacts V(D)J exons without the S region engagement seen in CSR-activated B cells. These findings support the notion that the 3′RR functions as a shared control center for CSR and SHM but that some of the functional components incorporated into the two centers are distinct.

## RESULTS

### An allele-specific SHM reporter system controls for antigen selection and BCR expression

To determine whether or not the 3′RR functions *in cis* to support V(D)J exon SHM in GC B cells, independent of potentially confounding effects on BCR expression and/or B cell selection, we used our previously described V(D)J “passenger” allele system (18). In this system, one *Igh* allele carries a productive B1-8 antibody IgH (“VB1-8”) V(D)J exon that supports B cell development and mediates the response to 4-hydroxy-3-nitrophenylacetyl (NP) immunization, while the passenger allele carries an otherwise identical VB1-8 exon sequence rendered nonproductive by nonsense mutations in its 5′ sequence (Fig. 1A). Because the passenger sequence cannot encode a functional IgH, its SHM pattern is not shaped by antigen-driven selection, and also because passenger-allele modifications do not alter BCR expression from the productive allele, this system is well suited to test cis-acting effects of distal enhancer elements on AID targeting. VB1-8/passenger embryonic stem (ES) cell clones were used for RAG2-deficient blastocyst complementation (RDBC) (38) to generate chimeric mice in which essentially all lymphocytes derive from the injected ES cells. We induced SHM in VB1-8/passenger chimeras by short-term (10-day) immunization with NP-chicken gamma globulin (NP-CGG), a regimen that induces splenic GC formation without imposing appreciable antigen-specific selection (48). Following immunization, we FACS-purified splenic GC (B220^+^CD38^−^GL7^+^) B cells and naive (B220^+^CD38^+^GL7^−^) B cells, amplified the productive and passenger VB1-8 sequences with allele-specific primers, and quantified SHM by high-throughput sequencing. We similarly purified Peyer’s patch (PP) GC and naive B cells and quantified their expected high constitutive levels of SHM (48). When the 3′RR was intact on both alleles, productive and passenger VB1-8 sequences from the same chimera showed highly similar mutation distributions and AID hotspot enrichment patterns in both splenic and PP GC B cells, and had near-background low SHM levels in naive B cells (SI Appendix, Figs. S2 and S3), confirming that the two alleles are equivalently accessible to AID and validating the passenger system as an internally controlled reporter of cis-acting regulatory inputs.

**Fig. 1.**
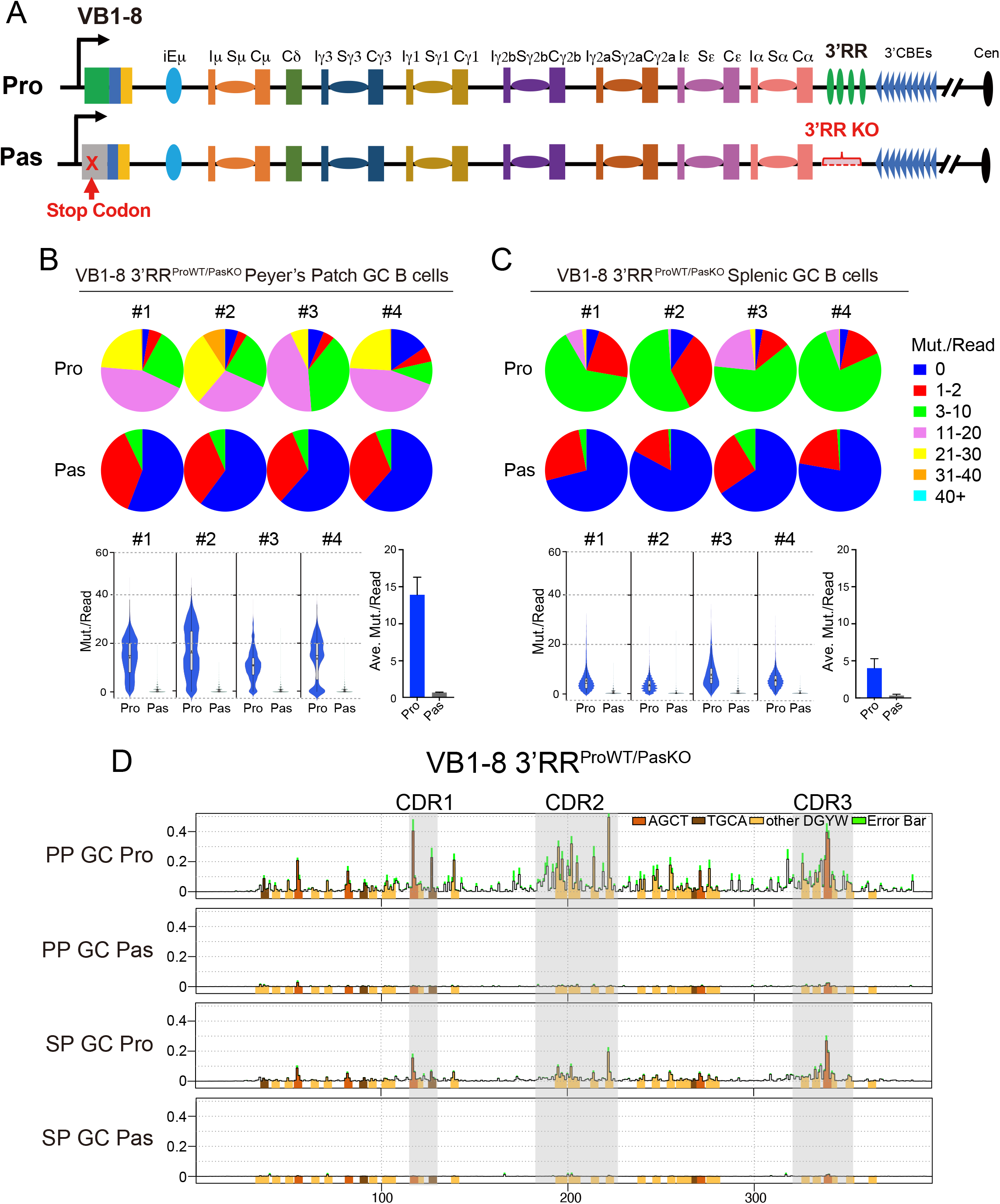
**3**′**RR deletion abolishes V(D)J exon SHM specifically *in cis*. (A)** Schematic of the *Igh* allele structure in the VB1-8 SHM passenger allele system. The productive (Pro) allele carries a functional VB1-8 V(D)J exon and an intact 3′RR; the passenger (Pas) allele carries an identical VB1-8 exon inactivated by two early stop codons and a 3′RR deletion. **(B, C)** Pie charts showing the proportion of sequences with the indicated number of mutations per sequence in productive and passenger VB1-8 alleles from Peyer’s patch and splenic GC B cells of four independent chimeras, with corresponding violin plots of mutations per read and bar graphs of mean (±SEM) mutations per read for productive versus passenger alleles. **(D)** AID hotspot mutation profiles (mean percentage of sequences with a mutation at each nucleotide position ± SEM) for Peyer’s patch and splenic GC B cell productive and passenger sequences. Orange, brown, and yellow marks indicate AGCT, TGCA, and other DGYW AID hotspot motifs, respectively; CDR1 to CDR3 regions are shaded.

### The 3′RR supports V(D)J exon SHM *in cis*

To test whether homozygous deletion of the 3′RR abrogates SHM of the VB1-8 productive and passenger alleles, we first deleted the 3′RR on both the productive and passenger VB1-8 alleles and assayed the effects on SHM in chimeras generated by RDBC as described above in both splenic GC and PP GC B cells and found that biallelic 3′RR deletion reduced SHM on both alleles to near background levels, with corresponding loss of AID hotspot enrichment (SI Appendix, Figs. S2-S5), confirming prior 3′J_H_4 findings (27) that the 3′RR is required for V(D)J exon SHM. To determine whether this requirement operates *in cis*, we deleted the 3′RR only on the passenger allele. To this end, we used the CRISPR/Cas9 system to introduce cuts downstream of both the VB1-8 exon and the 3′RR simultaneously. Because the two resulting DNA ends join much more frequently *in cis* (intrachromosomally) than *in trans*, we could identify ES clones retaining an intact 3′RR on the productive allele while carrying a 3′RR deletion specifically on the passenger allele, by sequencing across the joined deletion junction (see Materials and Methods, and SI Appendix, Fig. S1). Chimeras generated from this clone showed that passenger-allele-specific 3′RR deletion reduced SHM on the passenger allele to essentially background levels in both PP and splenic GC B cells, while SHM on the intact productive allele (present in the same nucleus of the same cells) was indistinguishable from that of wild-type GC B cells (Fig. 1 B-D; SI Appendix, Fig. S6). AID hotspot enrichment was correspondingly lost specifically on the 3′RR deleted passenger allele (Fig. 1D), and the residual low-level mutation on that allele showed little hotspot enrichment, consistent with nonspecific background from PCR or sequencing rather than AID activity. These results show that the 3′RR promotes V(D)J exon SHM almost exclusively *in cis*, with no detectable trans-acting contribution to SHM on the homologous 3′RR-intact allele.

### Cis-restricted 3′RR regulation of V(D)J exon SHM is reproduced in an independent reporter system

To confirm in an independent system that the 3′RR promotes V(D)J exon SHM *in cis*, we generated a second passenger allele reporter ES cell line. To reduce mapping problems in high-throughput assays such as 3C-HTGTS or GRO-seq caused by highly related upstream mouse V_H_s, we first generated a passenger allele ES line containing a productively rearranged human V_H_4-4/D2.2/J_H_6 exon knocked into both *Igh* alleles in place of the DQ52-J_H_4 region. For future studies, we also knocked-in a Vλ3/19Jλ2 exon in place of the four Jκs. We named this ES cell line TIV01 because its human VH4-4/D2-2/JH6 and Vλ3/19Jλ2 exons encode the variable regions of the heavy chain (HC) and light chain (LC) of the unmutated common ancestor (UCA) of the TIV01-652 antibody lineage, which was identified in plasma cell repertoires of a subject immunized with seasonal trivalent inactivated influenza vaccine (TIV) (49,50). To test the system, we immunized TIV01 chimeras generated by RDBC with sheep red blood cells (SRBCs) and collected GC and naive B cells from PP and spleen 10 days after immunization. The knock-in productive and passenger alleles underwent SHM in both splenic and PP GCs, with higher SHM frequency in PP GCs as previously reported (18), likely reflecting their chronic stimulation by commensal and gut antigens (51). Also, the SHM profiles of productive and passenger alleles were similar (SI Appendix, Figs. S7 and S8). As in the VB1-8 system, we generated TIV01 ES clones carrying an intact 3′RR on the productive allele and a 3′RR deletion on the passenger allele, and used RDBC to derive chimeric mice. When both alleles carried an intact 3′RR, productive and passenger TIV01 sequences, they again showed similar SHM levels and profiles in GC B cells and low background mutation levels in naive B cells (SI Appendix, Figs. S7 and S8). Passenger allele-specific 3′RR deletion selectively abolished SHM, including AID hotspot enrichment, on the passenger allele in both PP and splenic GC B cells, while productive-allele SHM was unaffected (Fig. 2). Naive B cells from the same chimeras showed uniformly low mutation levels on both alleles (SI Appendix, Fig. S9). Thus, in two independent V(D)J exon reporter systems, 3′RR deletion eliminates SHM specifically *in cis*.

**Fig. 2.**
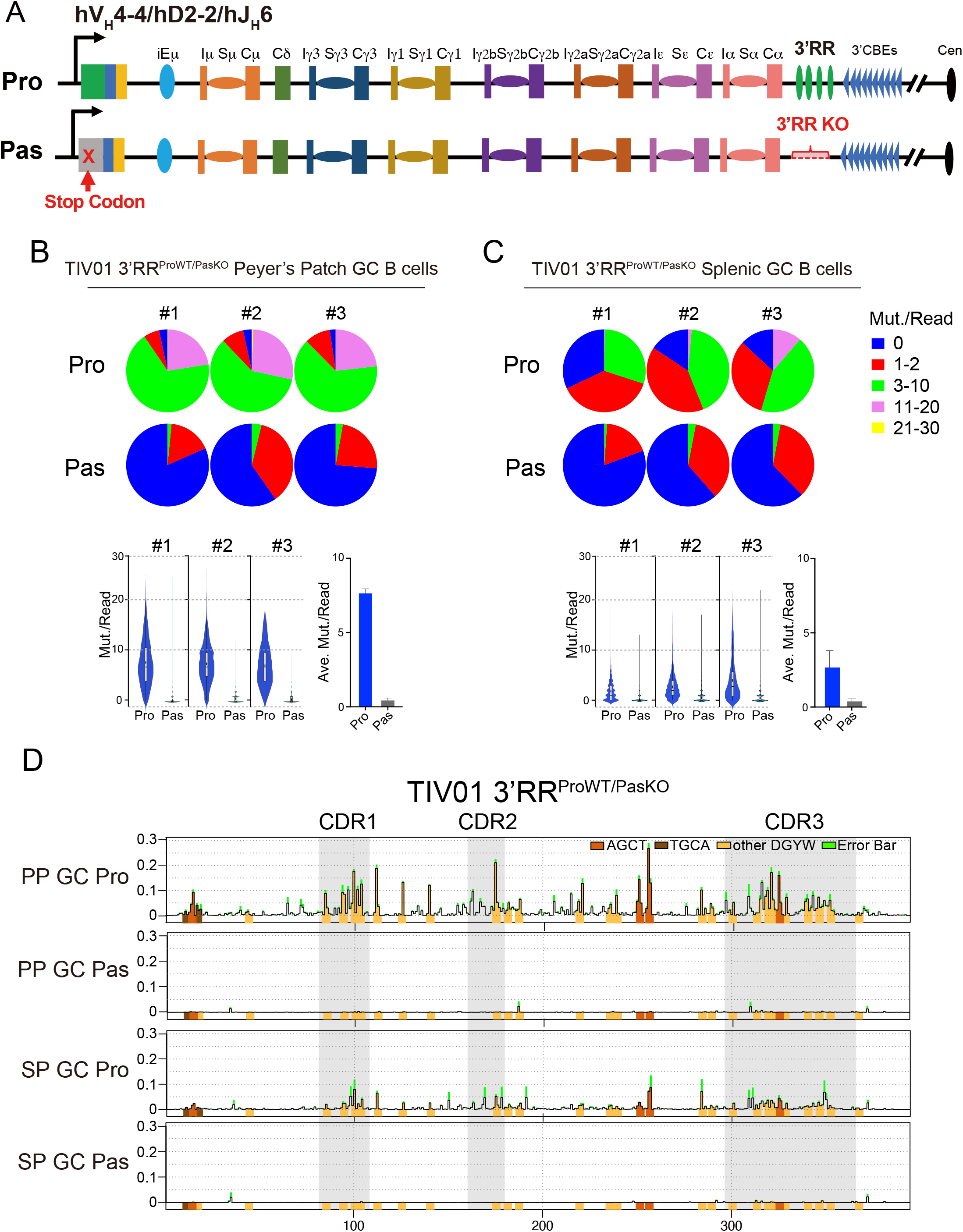
**Passenger-allele-specific 3**′**RR deletion abolishes SHM in an independent, TIV01 V(D)J exon reporter system. (A)** Schematic of the *Igh* allele structure in the TIV01 SHM passenger allele system. The productive (Pro) allele carries a functional human V_H_4-4/D2-2/J_H_6 exon and an intact 3′RR; the passenger (Pas) allele carries an identical human V(D)J exon inactivated by two early stop codons and a 3′RR deletion. **(B, C)** Pie charts, violin plots, and bar graphs of mutations per sequence/read for productive and passenger TIV01 alleles from Peyer’s patch and splenic GC B cells of three independent chimeras, as in Fig. 1 B and C. **(D)** AID hotspot mutation profiles for Peyer’s patch and splenic GC B cell productive and passenger TIV01 sequences, as in Fig. 1D.

### GC B cells lack detectable Iγ1 transcription

In the context of the SHM-C model, we hypothesized that GC B cells would not express I-region transcripts that would impede direct loop extrusion-mediated juxtaposition of the 3′RR with the V(D)J exon (33). To test this notion, we performed Rapid PRO-seq (rPRO-seq) (52) on two sets of naive splenic B cells isolated from SRBC-immunized TIV01 chimeras and activated *in vitro* with anti-CD40/IL-4 to activate transcription from Iγ1 and Iε promoters (Fig. 3A and SI Appendix, Fig. S11). We also performed rPRO-Seq on splenic GC B cells from the same two sets of SRBC-immunized TIV01 chimeras (Fig. 3A and SI Appendix, Fig. S11). For an additional repeat, we re-analyzed a published GRO-seq dataset for CSR-activated and GC B cells from SRBC-immunized VB1-8 knock-in mice (53) (Fig. 3B; SI Appendix, Fig. S12). CSR-activated B cells showed readily detectable transcription starting at Iγ1 and extending through the downstream Sγ1-Cγ1 region (Fig. 3A and B, upper panels). The transcripts observed across the Iγ1-Sγ1-Cγ1 region should reflect a mixture of Iγ1 promoter-initiated transcripts (“Iγ1-initiated transcription”) and diverse V(D)J exon promoter-initiated transcripts from alleles that had undergone CSR and, thereby, deleted the Iγ1 promoter (“γ1-switched transcription”). The proportion of Iγ1-initiated transcription relative to γ1-switched transcription in anti-CD40/IL-4-activated splenic B cells varies with the degree of CSR in each sample (Fig. 3A and B, SI Appendix Fig. S10 A and C; see legend). In contrast, GC B cells lacked detectable Iγ1-initiated transcription in all biological replicates from each model (Fig. 3A and SI Appendix, Fig. S11, lower panels), while retaining robust γ1-switched transcription (Fig. 3A and B, SI Appendix, Fig. S11, lower panels). CSR-activated B cells also showed, as expected (32, 54), Iε-initiated transcription and corresponding ε-switched transcription (SI Appendix, Fig. S12). In two of the three datasets no Iε-initiated or ε-switched transcription was detected in GC B cells; while a low level of ε-switched transcription was detected in the other (SI Appendix, Fig. S12A, B; lower panels; see legend). Together, these findings indicate that GC B cells do not undergo detectable I region-initiated transcription, consistent with the predictions of the SHM-C model (33).

**Fig. 3.**
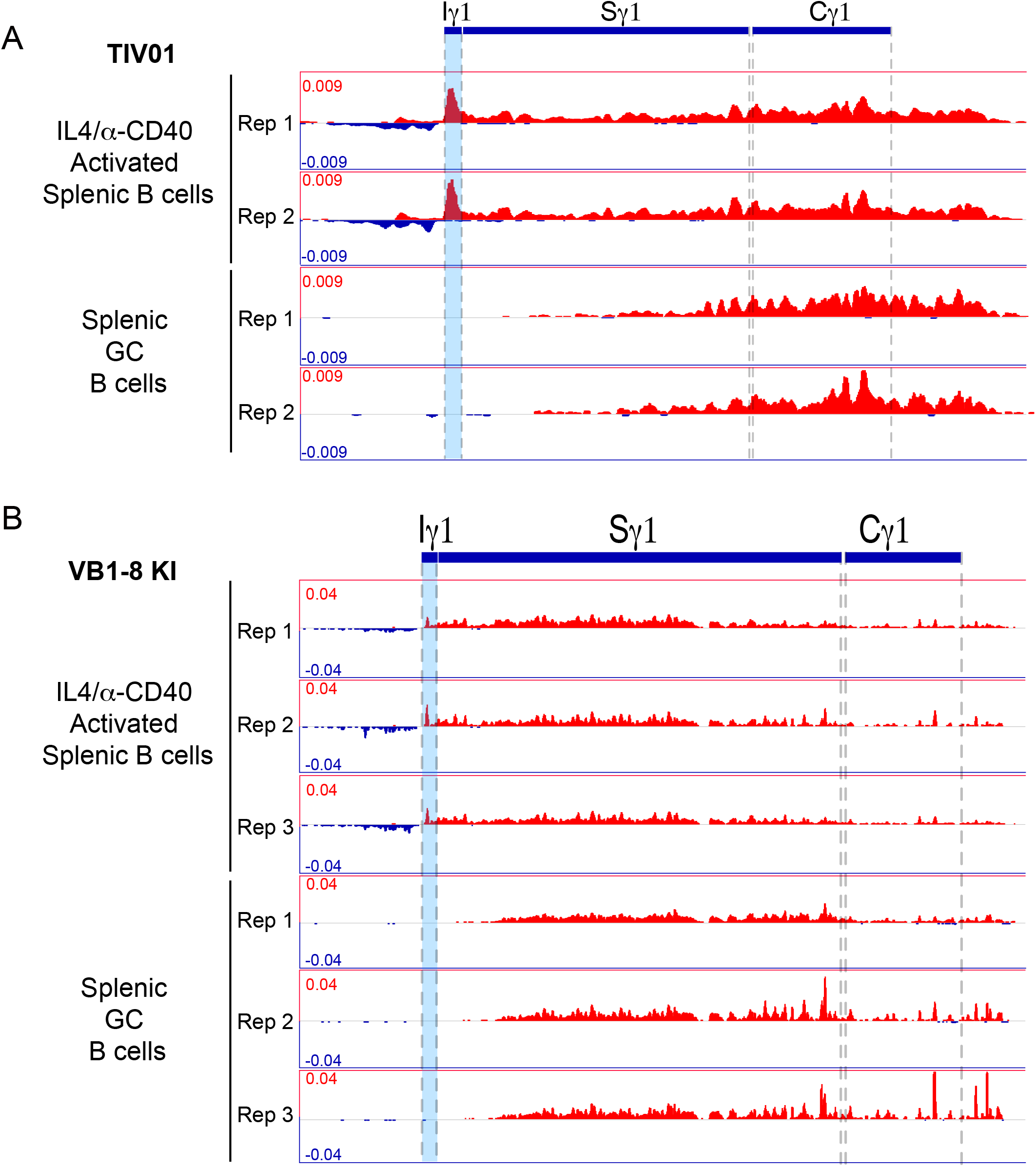
Transcription is undetectable at the **I**γ**1 promoter in GC B cells.** Rapid PRO-seq **(A)** and GRO-seq **(B)** profiles of nascent transcription across the Iγ1-Sγ1-Cγ1 region in anti-CD40/IL-4-activated splenic B cells and splenic GC B cells from TIV01 chimeras **(A)** or VB1-8 KI mice **(B)**. Activated B cells show a prominent Iγ1 peak (blue shading) that is not detected in GC B cells, indicating that GC B cells lack detectable Iγ1-initiated transcription. The Sγ1–Cγ1 signal in GC B cells reflects γ1-switched transcription from V(D)J promoters on alleles that have deleted the Iγ1 promoter. Signals from the VDJ exon to the 3′RR were normalized to percentage to allow comparison across batches, methods, and time points. The transcription landscapes from V(D)J exon to 3′RR region are shown in SI Appendix, Fig. S12.

### Interaction profiles of the IgH V(D)J exon in GC versus CSR-activated B cells

A further postulate of the SHM-C model was that the lack of I-region transcription in GC B cells would eliminate intervening impediments and allow the 3′RR and V(D)J exon to be directly juxtaposed by loop extrusion (33). To assess interaction profiles of the human V_H_4-4/D2-2/J_H_6 exon with other *Igh* sequences, we deleted the AID gene in the TIV01 ES cells to eliminate confounding effects of CSR on chromatin interaction analyses and used these ES cells for RDBC. IgM-expressing B cells form robust, constitutive splenic GCs in AID-deficient mice (16). To keep the protocol consistent with that used in AID-sufficient mice, we immunized TIV01 chimeras with SRBCs and isolated splenic naive and GC B cells. We further stimulated splenic naive B cells with anti-CD40/IL-4 to activate transcription from Iγ1 and Iε promoters. We used our high-resolution 3C-HTGTS with either V_H_4-4/D2-2/J_H_6 specific or 3′RR (HS4) specific baits to examine *Igh* chromatin interactions in TIV01 splenic naive B cells, anti-CD40/IL-4 activated splenic naive B cells, and splenic GC B cells (Fig. 4). These analyses revealed that the 3′RR HS4 enhancer interacted robustly with V(D)J exon -iEμ-Sμ-Cμ, Sγ1-Cγ1, and Sε-Cε locales in AID-deficient anti-CD40/IL-4-treated splenic naive B cells (Fig. 4A, top two tracks; red and pink shaded areas). In contrast, the 3′RR HS4 interacted robustly with the V(D)J exon locale in splenic naive and GC B cells without obvious contacts with intervening Sγ1-Cγ1 or Sε-Cε regions (Fig. 4A, lower four tracks). Conversely, the V(D)J exon interacted robustly with Sγ1-Cγ1, Sε-Cε, and 3′RR locales in AID-deficient anti-CD40/IL-4 treated splenic B cells (Figure 4B, top two tracks; pink and green shaded areas). In contrast, V(D)J exon interacted robustly with the 3′RR locale, but not with intervening S regions, in splenic naive and GC B cells (Fig. 4B). As expected (55), both baits had low-level interactions with the Cγ1/Cγ2b enhancer region in all samples (Fig. 4A and B, middle green shading area). We also note that the V(D)J exon and 3’RR interact with each other in all samples (Fig. 4; see Discussion). The broad interaction patterns we find for the V(D)J and HS4 baits across their various interaction locales in GC B cells is consistent with the SHM-C being assembled in GC B cells by chromatin loop extrusion-mediated juxtaposition of the 3′RR and the V(D)J exon, as was previously concluded for the CSR-C based on broad patterns with interacting sequences with the iEμ and HS4 baits (33).

**Fig. 4.**
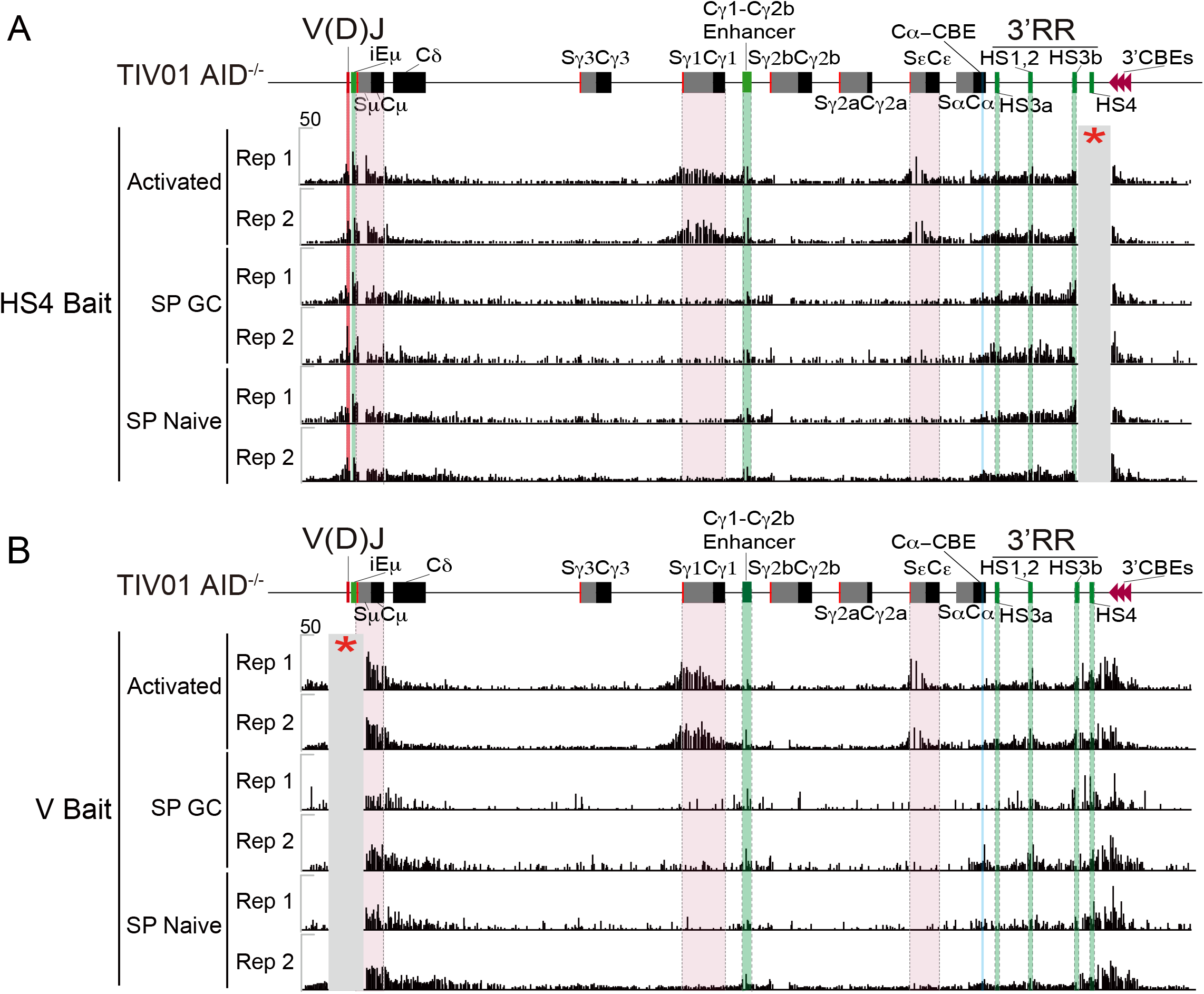
**The 3**′**RR interacts directly with the V(D)J exon in naive and GC B cells, without the S region engagement seen during CSR. (A, B)** 3C-HTGTS interaction profiles using a 3′RR HS4-specific bait **(A)** or a TIV01 V(D)J-specific bait **(B)** in anti-CD40/IL-4-activated, splenic GC (SP GC), and splenic naive (SP naive) from AID-deficient TIV01 chimeras. Map of the *Igh* constant-region locus indicating the V(D)J exon, iEµ, switch/constant regions, and 3′RR enhancers (HS3a; HS1,2; HS3b; HS4) and 3′CBEs. Asterisks indicate bait positions. Gray shaded bars indicate bait surrounding regions (±3 kb), whose signals were removed to avoid compromising normalization between samples and replicates. Red shaded bar indicates V(D)J exon. Pink shaded bars indicate SμCμ, Sγ1Cγ1, and SεCε regions. Green shaded bars indicate iEμ, Cγ1/Cγ2b enhancer, and 3’RR enhancers.

## DISCUSSION

Our passenger allele studies demonstrate, in two distinct models, that the 3′RR promotes V(D)J exon SHM in mouse GC B cells exclusively *in cis*. Passenger-allele-specific 3′RR deletion abrogated SHM on the passenger allele, whereas SHM on the productive allele remained at wild-type levels in both passenger allele systems (Figs. 1 and 2). Our reporter systems measure productive- and passenger-allele SHM within the same cell and are not confounded by impaired B cell receptor expression and related secondary effects on B development or GC selection that accompany homozygous 3′RR deletion (25,27). Our recent findings in an engineered human RAMOS GC B cell lymphoma SHM model are generally in agreement with our mouse model findings (56). While the normal human *IGH* locus has two copies of downstream C_H_ exons and 3′RRs (56,57), RAMOS cells carry only one functional *IGH* locus, as the other is involved in a *c-MYC* translocation (59). Deletion of both 3′RRs from the single RAMOS *IGH* allele substantially reduced, but did not eliminate SHM (56). Given the major difference in the organization of the mouse *Igh* and human *IGH* loci, the difference in the effects of complete 3′RR deletions in the mouse GC B cells and in the human RAMOS cell line might reflect differences in the SHM regulation in mouse versus human, but, in theory, could also reflect a cell line-related difference. In any case, our finding that the mouse 3′RR regulates V(D)J exon SHM *in cis* in GC B cells provides direct *in vivo* support for one of the major postulates of the loop extrusion-mediated SHM-C model.

In homozygous 3′RR-knockout mice, SHM was abrogated across the J_H_4-intron region despite only a partial reduction in germline transcription and largely preserved RNA polymerase II occupancy across that region (27). The RAMOS study also revealed that deletion of both human 3′RRs greatly reduced both SHM and AID occupancy without detectably altering V(D)J exon transcription, again linking the 3′RR to AID recruitment independent of its role in transcription *per se* (56). These findings are consistent with evidence that SHM patterns are established independently of local transcription (26,27,60,61). Our current passenger allele systems do not allow readily determining whether the 3′RR targets AID to the V(D)J exon *in cis* through a transcription-independent mechanism. However, the passenger-allele system can be modified by replacing the passenger or productive allele with distinctly different V(D)J exon sequence (18), in which case transcripts from the two alleles can be readily distinguished, allowing effects of passenger-allele-specific 3′RR deletion on V(D)J exon transcription to be measured directly, alongside SHM patterns, in both alleles within the same cells.

In mouse naive B cells, transcribed single 3′RR and iEµ-Sμ regions serve as dynamic loop extrusion impediments that lead to their juxtaposition via loop extrusion between them to form a nascent CSR-C (33). Subsequently, activation of the intervening I-region/S-region units promotes their synapsis with the Sμ and the 3′RR in the nascent CSR-C to convert it to an active CSR-C upon AID expression (33). Two other postulates of the GC SHM-C model were that GC B cells would not activate I region promoters and, as a result, intervening I-region transcription units would not represent impediments to loop extrusion-mediated interactions between the V(D)J exon and the 3′RR (33). In the RAMOS B cell lymphoma line system, an active SHM-C formed through interaction of the 3′RRs with the V(D)J exon, without detectable transcription of, or interaction with, the intervening S regions (56). In the current study, we tested both of above postulates in mouse GC B cells *in vivo*. First, we found that GC B cells lacked detectable transcription of Iγ1, or other I regions, while retaining downstream Sγ1-Cγ1 transcription, indicating the vast majority of IgG1-expressing GC B cells had already switched to IgG1 (Fig. 3; SI Appendix, Fig. S11). In this regard, we note that GC B-cell populations accumulate SHMs substantially from Day 8 to Day 14 after immunization (62). Thus, the lack of detectable I-region-initiated transcription in our GC B-cell populations analyzed at 10 days post-immunization, indicates that, at this stage of the GC response, ongoing CSR is infrequent (45). However, our findings do not exclude rare CSR events or CSR at earlier stages of the GC response (63). Second, as predicted by their lack of I-region transcription, GC B cells had robust 3′RR-V(D)J exon interactions with no detectable interactions of either the 3′RR or the V(D)J exon with intervening S regions (Fig. 4). Because the contact between the 3′RR and the V(D)J exon is already present in naive B cells, the SHM-C may be pre-formed, such that subsequent AID induction in GC B cells would suffice to initiate SHM. Consistent with this notion, in a human RAMOS cell line depleted for RAD21, a cohesin core component, the interaction between 3′RR and the V(D)J exon persisted for days in the absence of loop extrusion and supported robust SHM upon inducible AID expression (56).

Finally, our current studies strongly implicate cohesin-mediated loop extrusion in the assembly of the SHM-C complex in mouse GC B cells, as did recent studies in the RAMOS cell line (41, 56). However, further definitive evidence may be obtained, as was done for CSR (34), by testing whether or not insertion of strong loop extrusion impediments into the C_H_ locus between the 3’RR and V(D)J exon could downregulate assembly of the SHM-C and decrease SHM activity. Also, because the V(D)J and HS4 baits broadly interact across the ∼30-kb 3′RR region and the approximately 20-kb V(D)J/iEμ/Sμ/Cμ/Cδ region, respectively, in both GC and CSR-activated B cells, we cannot pinpoint the specific elements in these regions that are responsible for SHM versus CSR. Resolving this will require targeted deletion of individual elements on the passenger allele in our system. Correspondingly, further studies will be needed to address the mechanism by which AID is specifically targeted to S regions during CSR in the CSR-C, and to the closely linked V(D)J exon just upstream during SHM in the GC B cell SHM-C. In this regard, it has been elegantly demonstrated that transcripts from the AID-hotspot motif-rich S regions target AID to S regions in the CSR-C (37). However, V(D)J exon sequences are not similarly rich in AID-hotspots, suggesting a potentially different, as yet unknown mechanism of AID targeting in GC B cells. Our *in vivo* passenger allele system should provide a useful system for addressing that mechanism.

## MATERIALS AND METHODS

### Mice

Wild-type C57BL/6 mice were purchased from Charles River Laboratories International. Rag2^−/−^ mice on the 129S6SvEvTac/C57BL/6 background were maintained in the lab. AID-deficient (Aicda^−/−^) mice (used as negative controls for FACS analysis) on the C57BL/6 background were described previously (33). Targeted ES cells were used to generate chimeric mice with ES-cell-derived lymphocytes by RAG2-deficient blastocyst complementation (38), and chimeras were analyzed at 6 to 12 weeks of age. All animal experiments were approved by the Institutional Animal Care and Use Committee of Boston Children’s Hospital.

### Generation of Targeted ES Cells

The VB1-8 passenger-allele ES cell system was described previously (18, 64). The TIV01 line was generated by knocking in a human V_H_4-4/D2-2/J_H_6 exon in place of the endogenous DQ52-J_H_4 region on both *Igh* alleles (49,50,65). The 3′RR was deleted on the passenger allele, or both alleles. AID-deficient TIV01 ES cells were used to generate chimeras for 3C-HTGTS to eliminate confounding effects of CSR on chromatin interactions.

### DSB-Based Genotyping Assay

To determine which allele carried the 3′RR deletion, gRNA-CRISPR/Cas9 cuts were introduced simultaneously downstream of the V(D)J exon and at the 3′ end of the HS4 enhancer within the 3′RR; the 3′RR deletion eliminates the HS4-side cut site (SI Appendix, Fig. S1). On the 3′RR-intact allele, the two ends rejoin almost exclusively *in cis*, excising the intervening sequence and generating a deletion junction; on the 3′RR-deleted allele, no junction forms. Junctions were PCR-amplified from ES cell genomic DNA with a forward primer in the V(D)J exon and a reverse primer flanking the expected joining site (SI Appendix, Table S1) and Sanger-sequenced. Because the productive and passenger alleles differ at defined positions within the amplicon, the mixed chromatogram reports both alleles: double peaks at discriminating positions indicate junction products from both alleles (3′RR intact on both), whereas single peaks identify the 3′RR-intact allele and, by exclusion, the other allele carrying the 3′RR deletion.

### Immunization and GC B Cell Isolation

VB1-8 chimeras were immunized intraperitoneally with 100 μg NP-chicken gamma globulin (NP-CGG; Biosearch Technologies) precipitated in Imject Alum (Thermo Fisher Scientific) and analyzed 10 days later. This regimen induces GC formation without imposing appreciable antigen-specific selection on the productive or passenger VB1-8 allele (18, 48). TIV01 chimeras were immunized with 5×10^8^ sheep red blood cells (SRBC) (Colorado Serum Company, 31112) for 10 days. Single-cell suspensions from spleen and Peyer’s patches were enriched for B cells with CD45R (B220) MicroBeads (Miltenyi Biotec, 130-049-501) and for GC B cells with the mouse Germinal Center B Cell (PNA) MicroBead Kit (Miltenyi Biotec, 130-110-479), and stained with PE-conjugated anti-B220 (1:2000; eBioscience, 12-0452-82), APC-conjugated anti-CD38 (1:200; eBioscience, 17-0381-82), and FITC-conjugated anti-GL7 (1:200; eBioscience, 11-5902-82) antibodies. GC B cells (B220^+^CD38^−^GL7^+^) and naive B cells (B220^+^CD38^+^GL7^−^) were isolated by flow-cytometric sorting, and genomic DNA was purified by phenol-chloroform extraction followed by ethanol precipitation, with glycogen and sodium acetate added to improve precipitation efficiency.

### SHM-Seq Library Preparation

Genomic DNA from all sorted GC and naive B cells was amplified with allele-specific primers flanking the rearranged V(D)J exon (SI Appendix, Table S1), and sequencing adapters and sample barcodes were added in a second round of PCR (18). Libraries were pooled and sequenced on Illumina MiSeq or NextSeq platforms (2×300-bp paired-end).

### SHM-Seq Data Analysis

Reads were demultiplexed with fastq-multx and adapter-trimmed with SeqPrep. Because the productive-allele-specific primer shares a 10-bp region with the passenger allele, productive-allele libraries can contain passenger-allele reads arising from mis-priming during the first round of PCR; these contaminating reads were identified and removed by scoring each read at the two nucleotide positions that distinguish the productive and passenger alleles (the passenger allele carries two in-frame stop codons introduced downstream of the V(D)J exon start codon) and discarding reads that matched the passenger allele at both positions. Reads were aligned to the appropriate allele reference sequence (SI Appendix, Table S2) with Bowtie2. Nucleotide mismatches were scored as mutations only at positions with an Illumina quality score >20 (predicted error rate <1%). Duplicate sequences were retained. SHM frequency is reported as the percentage of sequences carrying a mutation at each nucleotide position, and AID hotspot enrichment was quantified at DGYW motifs, with the palindromic AGCT and TGCA motifs considered separately.

### 3C-HTGTS

3C-HTGTS was performed as previously described (33) on naive, GC, and anti-CD40/IL-4-activated splenic B cells from AID-deficient TIV01 chimeras. Briefly, cells were cross-linked with 2% formaldehyde for 10 min and quenched with 125 mM glycine; chromatin was digested with NlaIII (New England Biolabs) overnight at 37°C, proximity-ligated with T4 DNA ligase overnight at 16°C, and de-cross-linked with Proteinase K. DNA was purified by phenol-chloroform extraction, sonicated, and linear-amplified (LAM-PCR) from biotinylated bait primers targeting the TIV01 V(D)J exon or the 3′RR HS4 enhancer (SI Appendix, Table S1); products were captured on streptavidin C1 beads, ligated to bridge adapters, amplified by nested PCR, size-selected (500-1000 bp), and sequenced as 2×300-bp paired-end libraries. Reads were aligned to a reference genome containing the engineered *Igh* allele; only reads mapping to the *Igh* interval spanning the V(D)J exon through the 3′RR, which contained the overwhelming majority of bait-derived junctions, were retained for visualization, and for quantitative comparison, libraries were normalized by random subsampling to equal numbers of junctions within this interval.

### Transcriptional Profiling

Nascent transcription in activated and GC B cells from TIV01 chimeras was profiled by rapid PRO-seq (52), following the original protocols. Libraries from both methods were sequenced as paired-end reads. Reads were aligned with Bowtie2 (66), processed with SAMtools (67) and BEDTools (68). Because the GRO-seq and rapid PRO-seq adapter-ligation schemes place the sequenced reads on opposite strands relative to the nascent RNA, positive and negative values were adjusted accordingly when generating strand-specific bigWig coverage tracks and during visualization. Transcription signals from V(D)J exon to 3′RR region, containing the Iγ1-Sγ1-Cγ1 region, were normalized to percentage for better comparison across different batches of experiments performed at various timepoints using different methods.

## Data, Materials, and Software Availability

High-throughput sequencing data reported in this paper (allele-specific SHM sequencing, 3C-HTGTS, and PRO-seq) have been deposited in the Gene Expression Omnibus (GEO) database under accession numbers GSE345445, GSE345441, and GSE345442, respectively. The GRO-seq data from VB1-8 knock-in mice were previously published (53) and are available under accession number GSE62296. All other data are included in the main text or SI Appendix.

## ACKNOWLEDGMENTS

This work was supported by NIH grant 5R37AI077595 and the Boston Children’s Hospital Department of Medicine. Yuxiang Zhang was supported by a Damon Runyon Cancer Research Foundation Fellowship. Kai Xu is supported by a Cancer Research Institute Irvington Postdoctoral Fellowship (CRI14501). F.W.A. is an investigator of the Howard Hughes Medical Institute. We thank members of the Alt laboratory and core facility staff for technical assistance with ES-cell targeting, animal husbandry, flow cytometry, and sequencing. We thank Pradeep Kumar Reddy Cingaram and Ramin Shiekhattar from University of Miami Miller School of Medicine for providing the rapid PRO-seq protocol and technical support.

## Author Contributions

K.X., Y.Z., L.Z., and F.W.A. designed research; K.X., Y.Z., L.Z., C.W., X.Z., H.C., A.C.W., C.P., B.D.O., A.Y.Y., J.H., T.W., X.L., and F.L.M. performed research and contributed new reagents/analytic tools; K.X., Y.Z., L.Z. and F.W.A. analyzed data; K.X., Y.Z., and F.W.A. wrote the paper; other authors contributed to polishing the paper.

