## Supplementary File for "The 3′ *Igh* Regulatory Region Interacts with the V(D)J Exon to Control Somatic Hypermutation *in cis*"

**Email:** alt@enders.tch.harvard.edu

**This PDF file includes:**

Figures S1 to S12

Tables S1 and S2

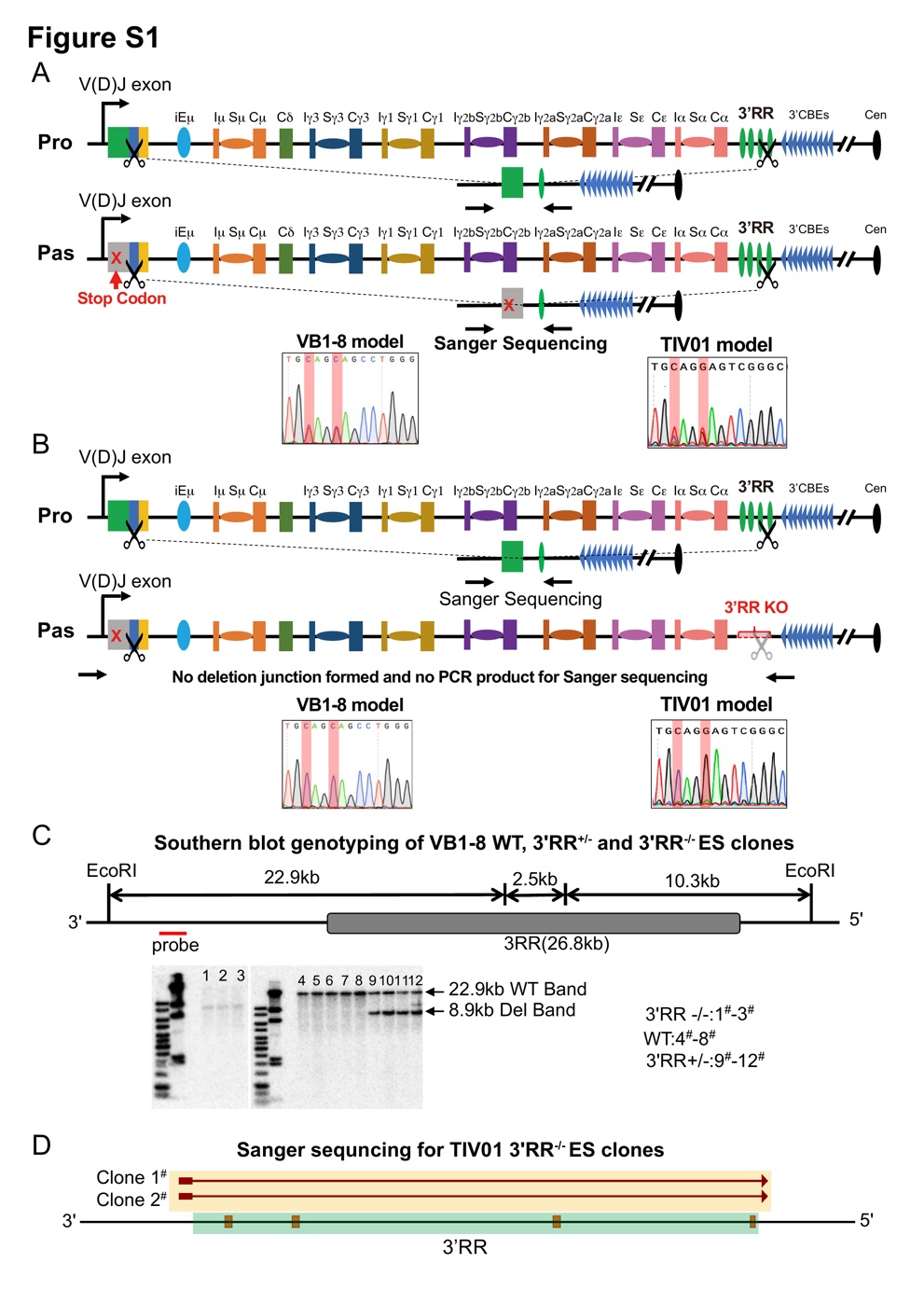

**Fig. S1. DSB-based genotyping to identify the 3′RR-deleted allele.** Cas9–gRNA cuts (scissors) were introduced downstream of the V(D)J exon and at the 3′ end of HS4. Because the cut ends rejoin mainly in cis, only alleles with an intact 3′RR form a deletion junction that can be PCR-amplified (arrows, primers) and Sanger sequenced. **(A)** With the 3′RR intact on both alleles, junctions form on both, so sequencing shows double peaks at the positions that distinguish the productive (Pro) and passenger (Pas) alleles (highlighted, including the passenger stop-codon mutations) in the VB1-8 and TIV01 models. **(B)** With the 3′RR deleted on the passenger allele, no junction forms on that allele, so only the productive allele is amplified and sequenced, showing single peaks without stop-codon mutations. For TIV01 passenger allele-specific 3′RR deletion clones, Sanger sequencing confirmed that the gRNA target sites and sequencing primer binding sites were intact. **(C)** Southern blot genotyping of 3’RR-deleted ES clones. **(D)** Sanger sequencing of TIV01 ES clones 3’RR deleted heterozygous for the 3′RR deletion.

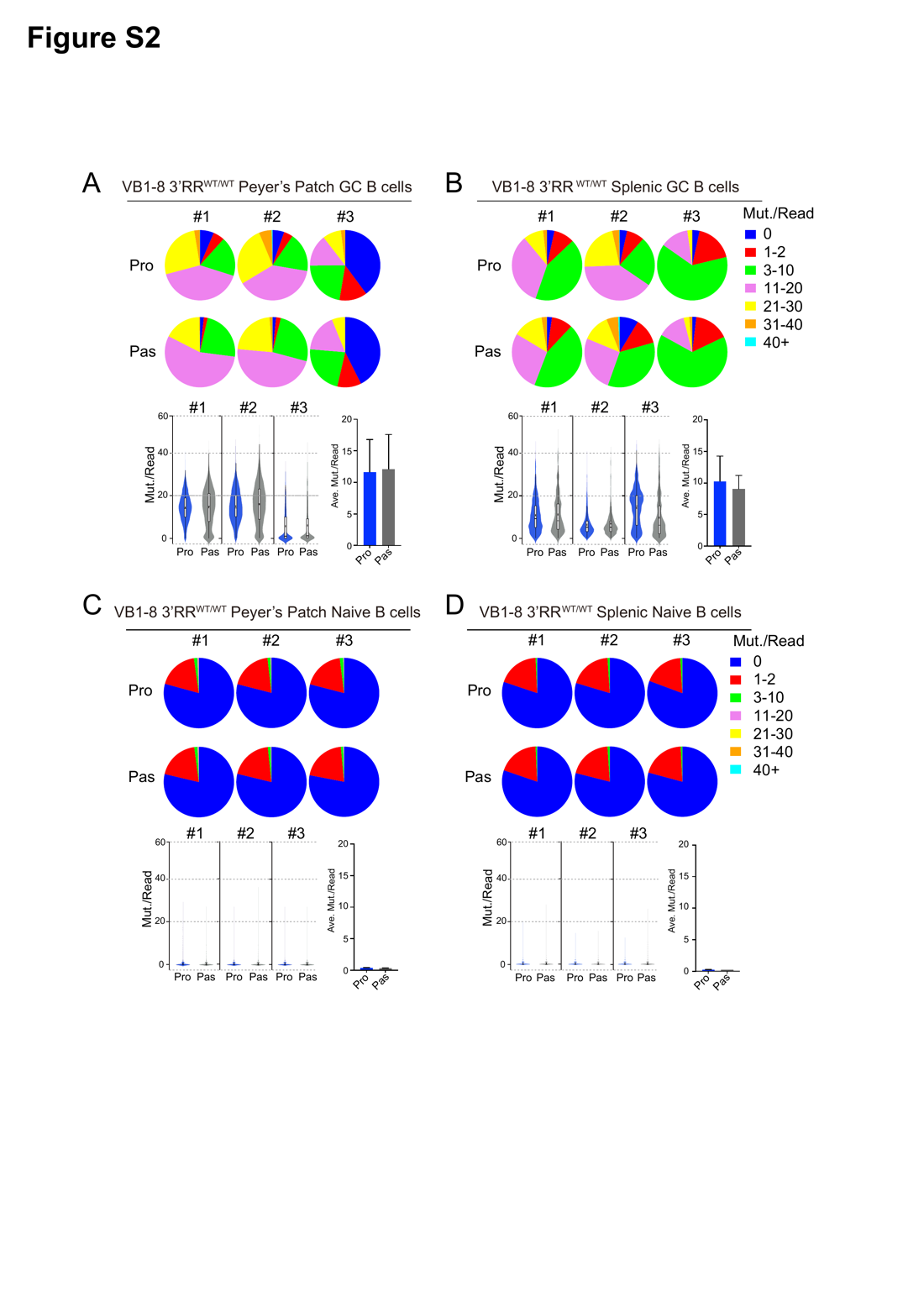

**Fig. S2. Productive and passenger alleles show equivalent SHM in VB1-8 3′RR intact GC B cells, and background mutation in naive B cells. (A, B)** Pie charts, violin plots, and bar graphs of mutations per read for productive (Pro) and passenger (Pas) VB1-8 alleles from Peyer’s patch **(A)** and splenic **(B)** GC B cells of three VB1-8 3′RR intact chimeras. **(C, D)** Plots for mutation levels in naive B cells from Peyer’s patches **(C)** and spleen **(D)** from the same chimeras as in (**A,** **B).**

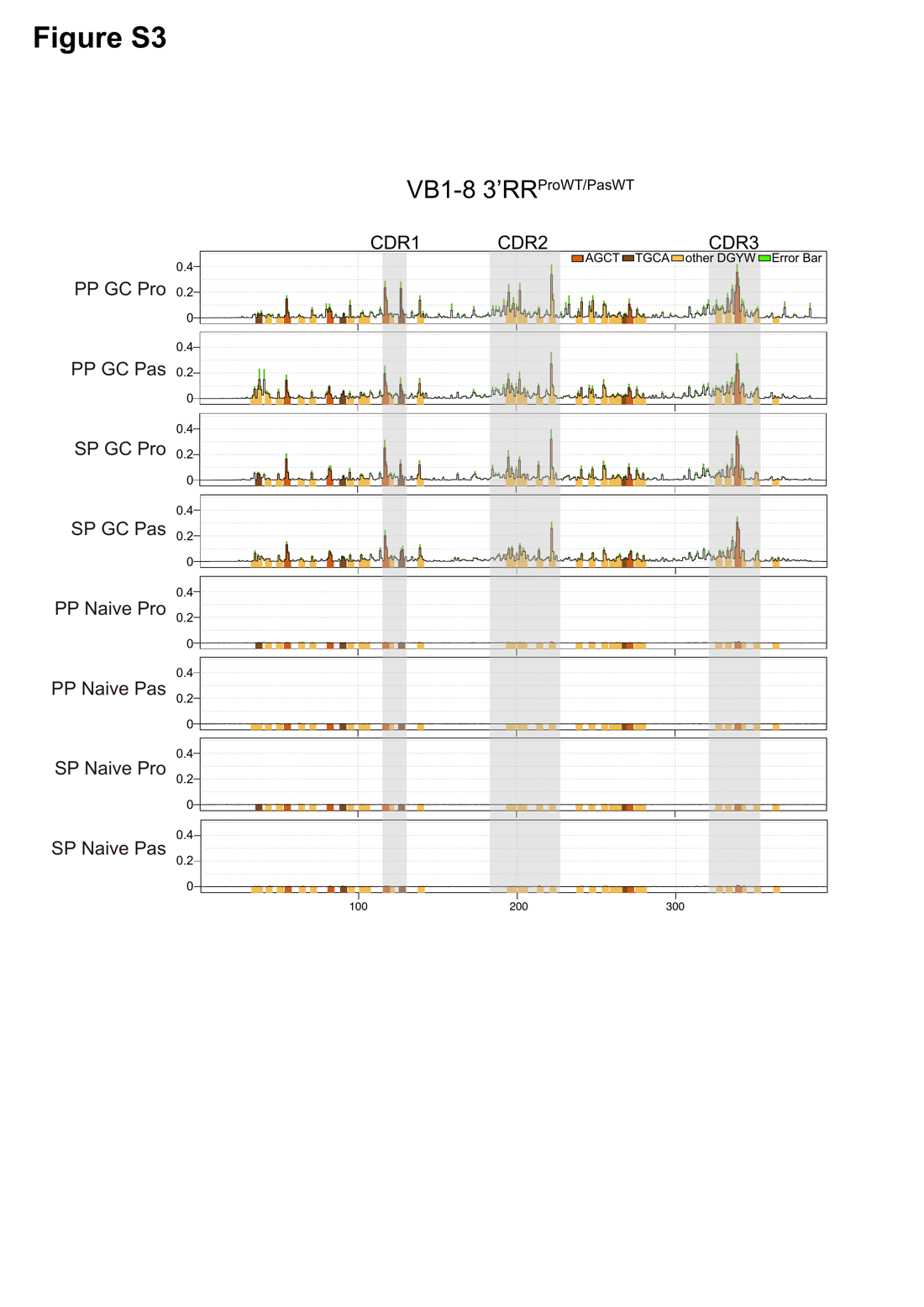

**Fig. S3. AID hotspot profiles in VB1-8 3′RR intact B cells.** Mutation profiles of VB1-8 productive (Pro) and passenger (Pas) alleles in VB1-8 3′RR intact Peyer’s patch (PP) and splenic (SP) GC and naive B cells. Mutation frequency (mean ± SEM) is shown at each nucleotide position of the VB1-8 exon. AGCT, TGCA, and other DGYW AID hotspots are orange, brown, and yellow, respectively; CDR1-3 are shaded.

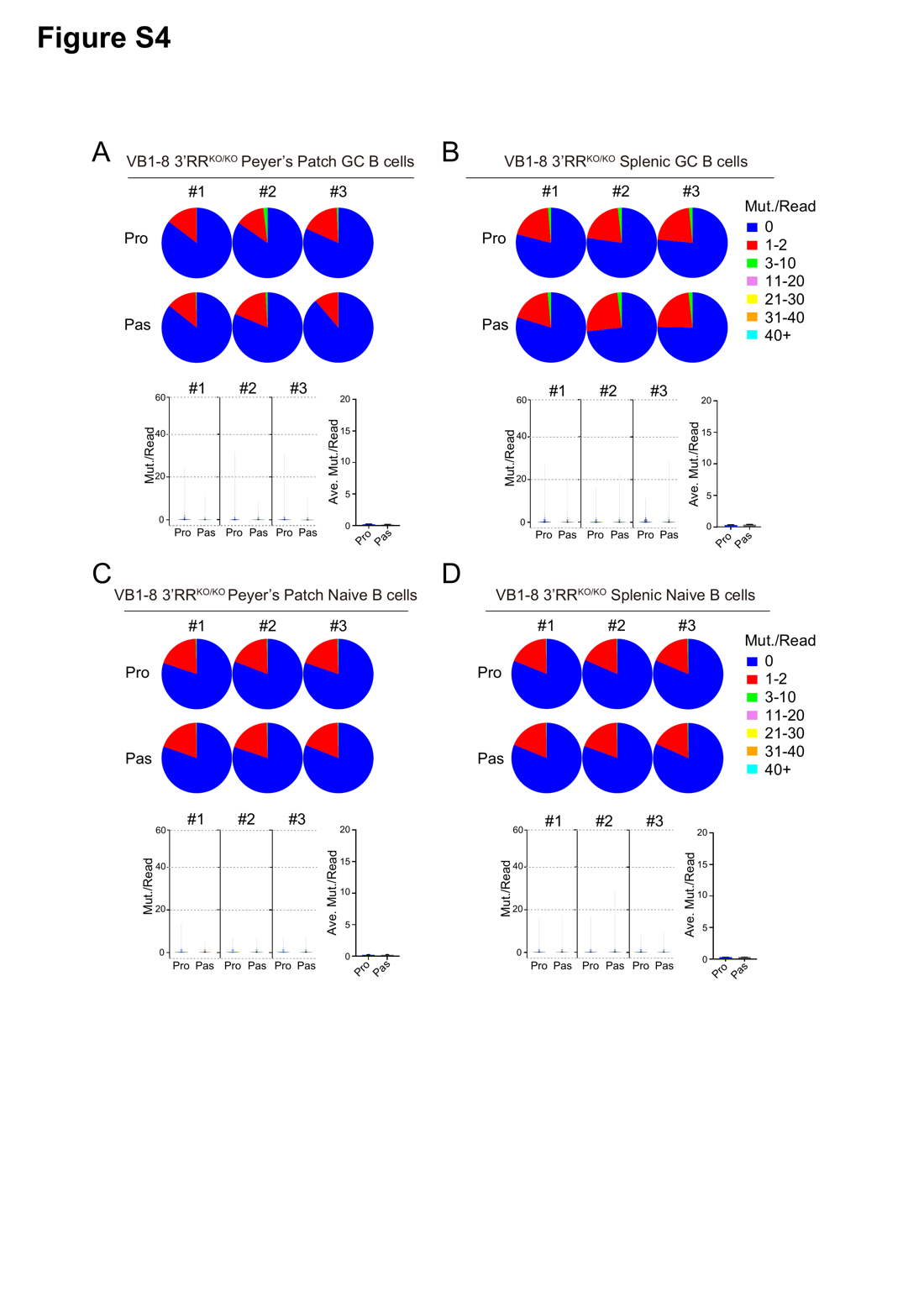

**Fig. S4. Biallelic 3′RR deletion reduces SHM to background on both VB1-8 alleles. (A, B)** Pie charts, violin plots, and bar graphs of mutations per read for VB1-8 productive (Pro) and passenger (Pas) VB1-8 alleles from Peyer’s patch **(A)** and splenic **(B)** GC B cells of three VB1-8 3′RR^KO/KO^ chimeras. **(C, D)** Plots for mutation levels in naive B cells from Peyer’s patches **(C)** and spleen **(D)** from the same chimeras as in (**A,** **B).**

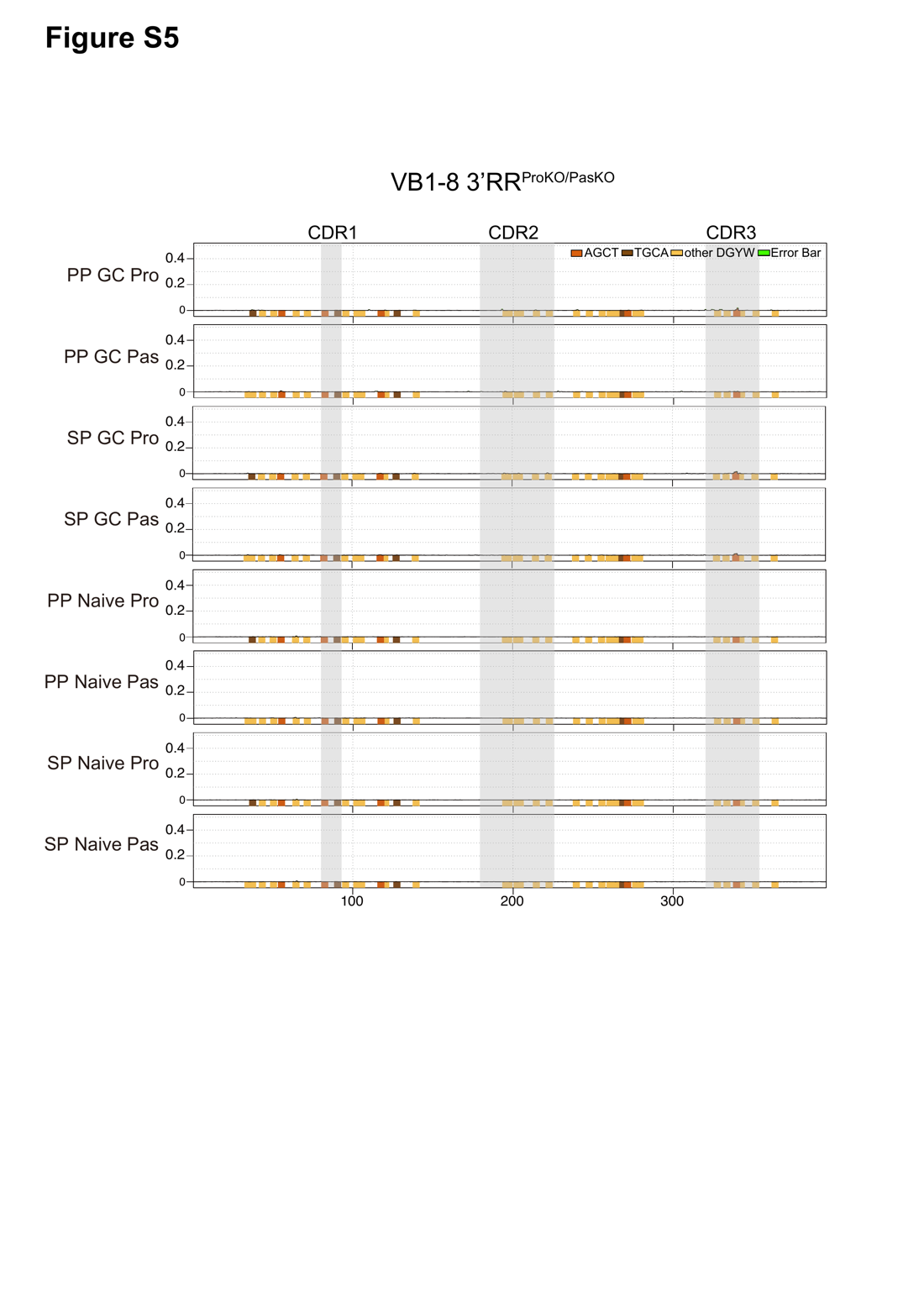

**Fig. S5. AID hotspot profiles are lost on both VB1-8 alleles after biallelic 3′RR deletion.** Mutation profiles of VB1-8 productive (Pro) and passenger (Pas) alleles in 3′RR^KO/KO^ Peyer’s patch (PP) and splenic (SP) GC and naive B cells. Mutation frequency (mean ± SEM) is shown at each nucleotide position of the VB1-8 exon. AGCT, TGCA, and other DGYW AID hotspots are orange, brown, and yellow, respectively; CDR1-3 are shaded.

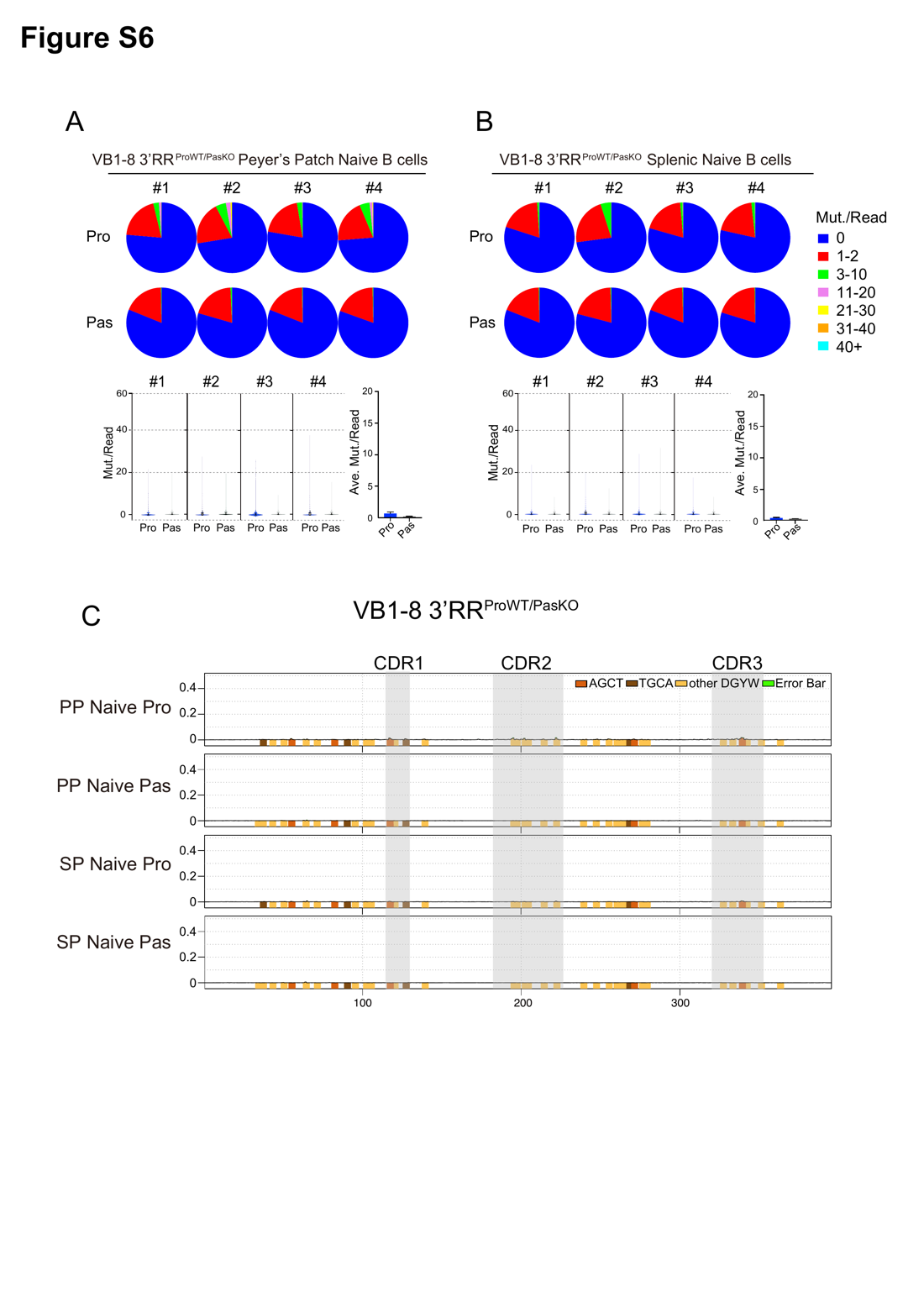

**Fig. S6. Background mutations in VB1-8 3′RR^ProWT/PasKO^ naive B cells.** **(A, B)** Pie charts, violin plots, and bar graphs of mutations per read for VB1-8 productive and passenger alleles in 3′RR^ProWT/PasKO^ Peyer’s patch **(A)** and splenic **(B)** naive B cells from 4 biological replicates. **(C)** AID hotspot mutation profiles for productive (Pro) and passenger (Pas) allele in 3′RR^ProWT/PasKO^ Peyer’s patch (PP) and splenic (SP) naive B cells. Mutation frequency (mean ± SEM) is shown at each nucleotide position of the VB1-8 exon. AGCT, TGCA, and other DGYW AID hotspots are orange, brown, and yellow, respectively; CDR1-3 are shaded.

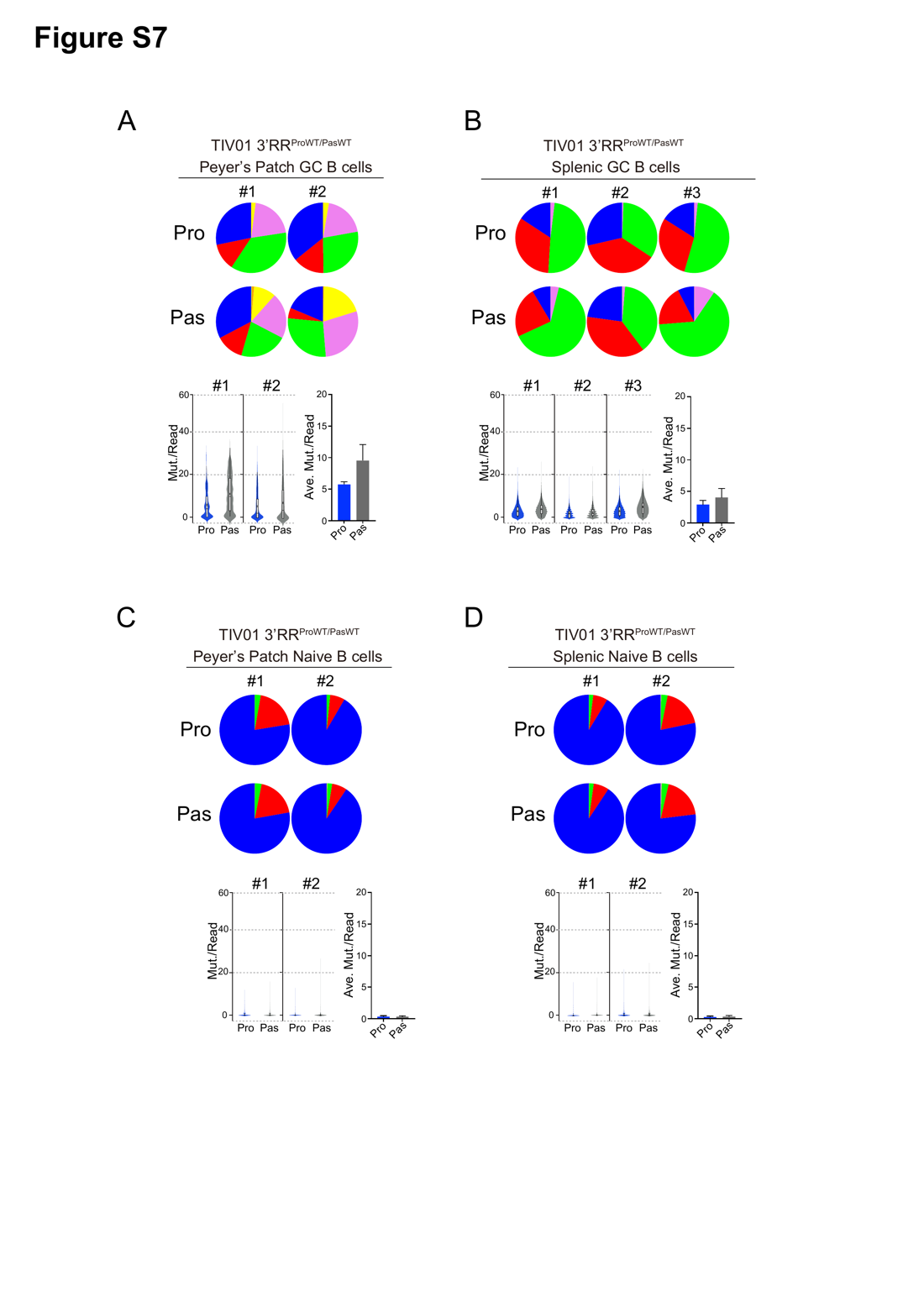

**Fig. S7. Productive and passenger alleles show equivalent SHM in TIV01 3′RR intact GC B cells, and background mutation in naive B cells. (A, B)** Pie charts, violin plots, and bar graphs of mutations per read for TIV01 productive (Pro) and passenger (Pas) alleles from Peyer’s patch **(A)** and splenic **(B)** GC B cells of two or three groups of TIV01 3′RR intact chimeras. **(C, D)** Plots for mutation levels in naive B cells from Peyer’s patches **(C)** and spleen **(D)** from the same chimeras as in (**A,** **B).**

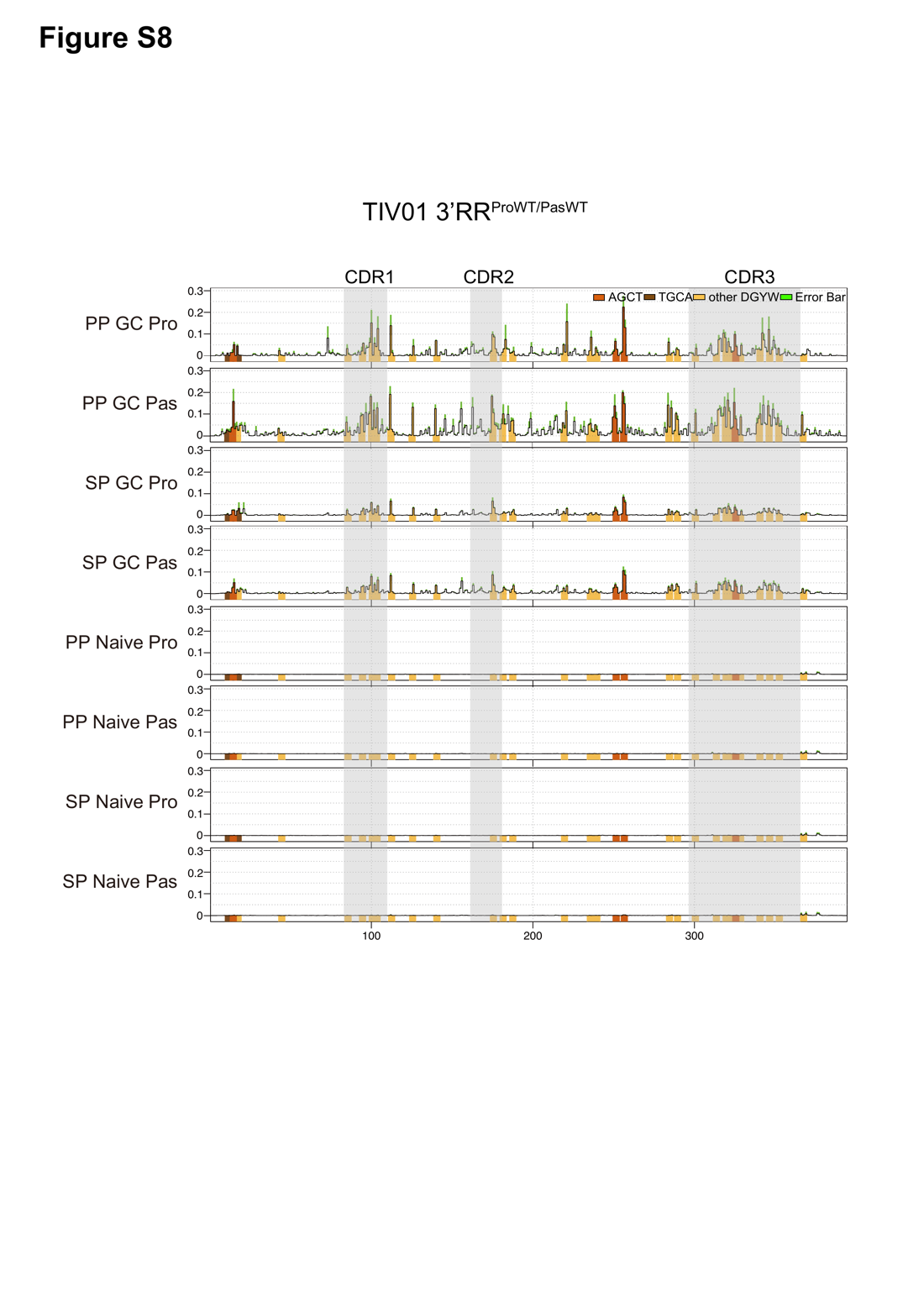

**Fig. S8. AID hotspot profiles in TIV01 3′RR intact B cells.** Mutation profiles of TIV01 for productive (Pro) and passenger (Pas) alleles in TIV01 3′RR intact Peyer’s patch (PP) and splenic (SP) GC and naive B cells. Mutation frequency is shown at each nucleotide position of the TIV01 exon. AGCT, TGCA, and other DGYW AID hotspots are orange, brown, and yellow, respectively; CDR1-3 are shaded.

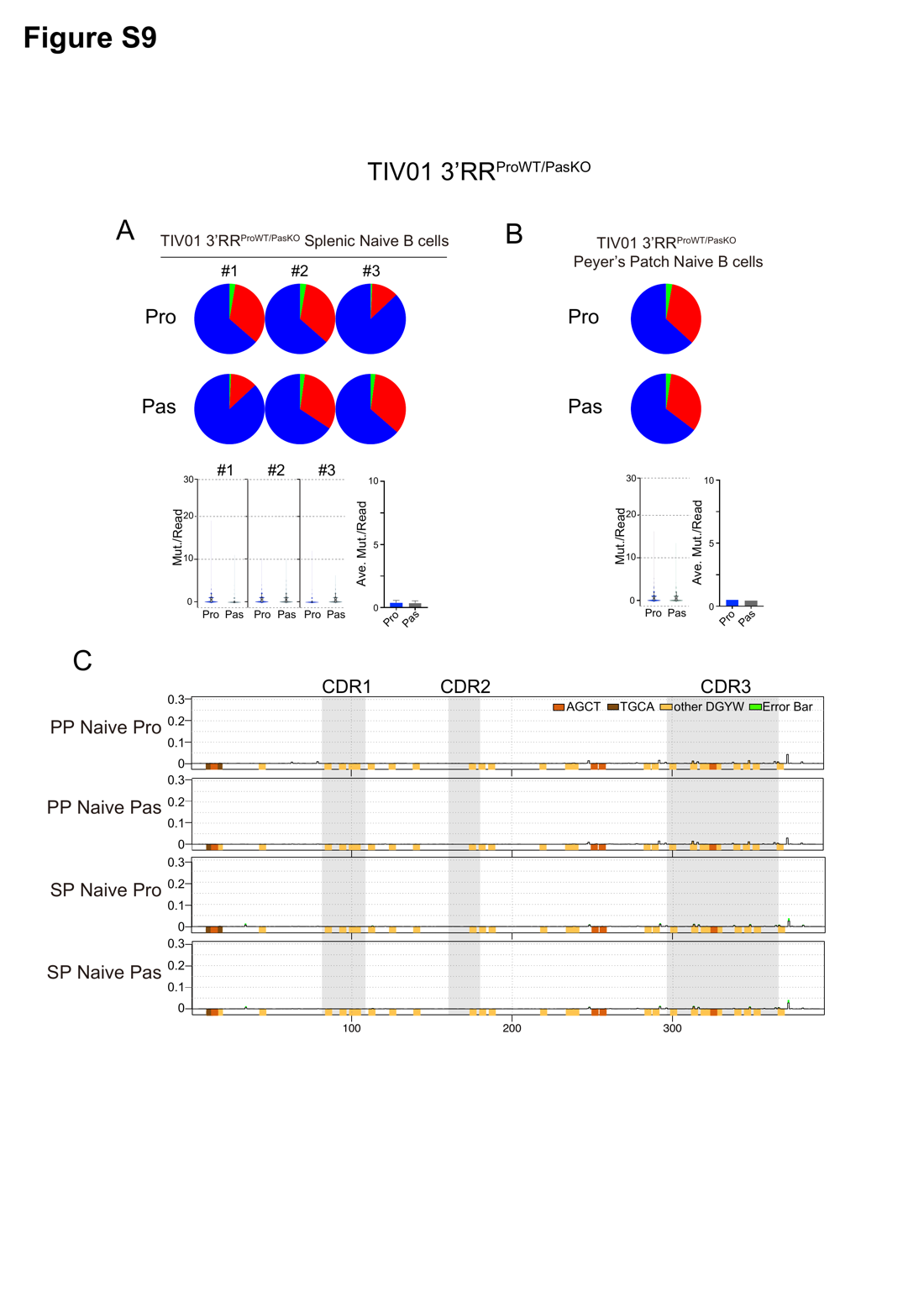

**Fig. S9. Background mutations in TIV01 3′RR^ProWT/PasKO^ naive B cells.** **(A, B)** Pie charts, violin plots, and bar graphs of mutations per read for TIV01 productive and passenger alleles in TIV01 3′RR^ProWT/PasKO^ splenic **(A)** and Peyer’s patch **(B)** naive B cells. **(C)** AID hotspot mutation profiles for productive (Pro) and passenger (Pas) allele in TIV01 3′RR^ProWT/PasKO^ Peyer’s patch (PP) and splenic (SP) naive B cells. Mutation frequency is shown at each nucleotide position of the TIV01 exon. AGCT, TGCA, and other DGYW AID hotspots are orange, brown, and yellow, respectively; CDR1-3 are shaded.

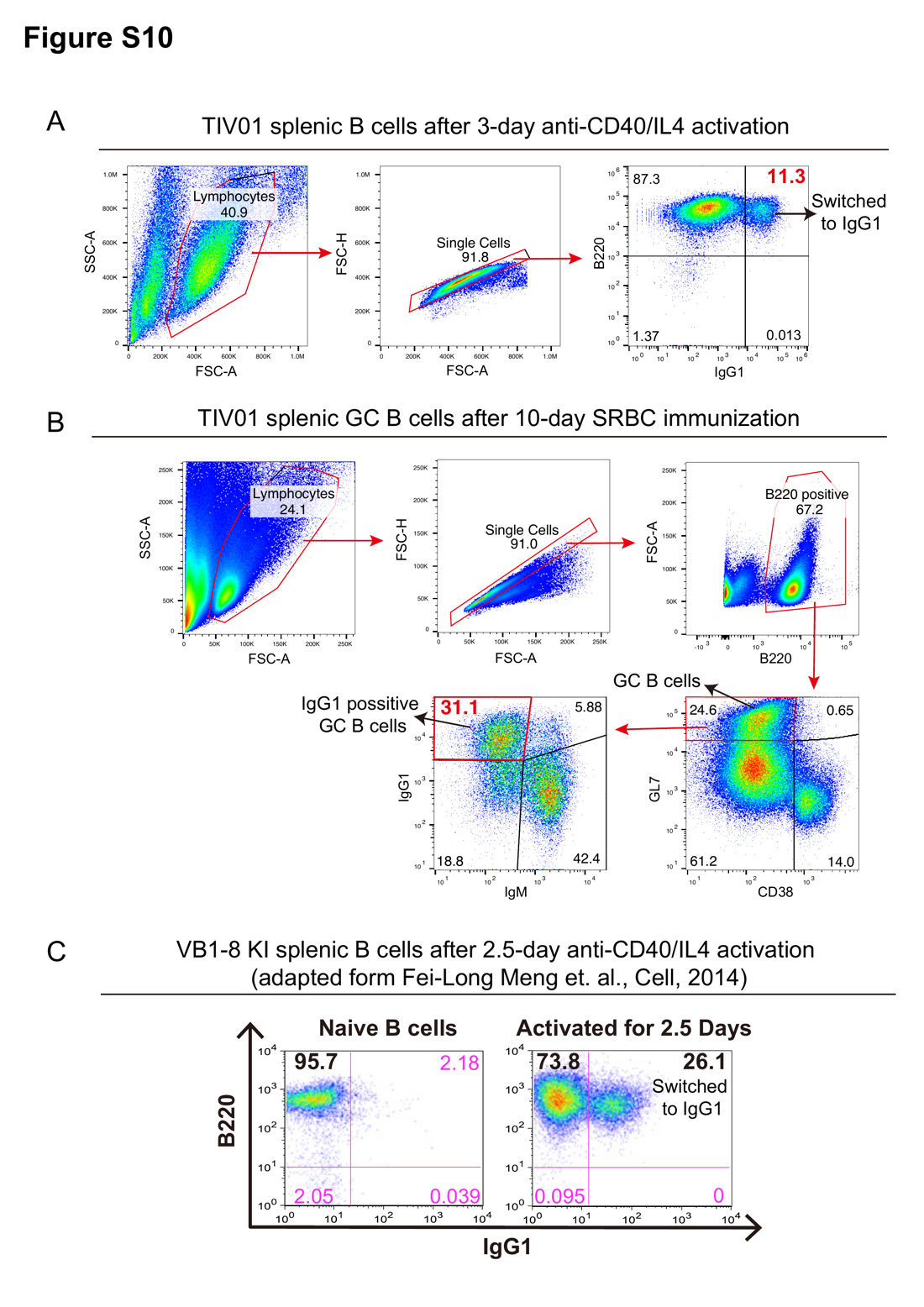

**Fig. S10.** **CSR to IgG1 in activated and GC B cells. (A)** TIV01 splenic B cells activated with anti-CD40/IL-4 for 3 days, gated on lymphocytes and single cells and analyzed for B220 and surface IgG1. **(B)** TIV01 splenic B cells sorted and analyzed after 10-day SRBC immunization, gated on lymphocytes, single cells, and B220^+^ cells; GC B cells (GL7^+^CD38^-^) are sorted and analyzed for IgG1 and IgM. Red geometry showing the gating strategies. **(C)** FACS analysis of splenic naive B cells and anti-CD40/IL-4 activated B cells from VB1-8 knock-in mice, adapted from Ref 52. Numbers are percentages of the parent gate. The stronger Iγ1 transcription in TIV01 B cells (Fig. 3A) than in VB1-8 KI B cells (Fig. 3B) may be due to the lower proportion of IgG1⁺ cells, reflecting less CSR to IgG1 in activated TIV01 B cells.

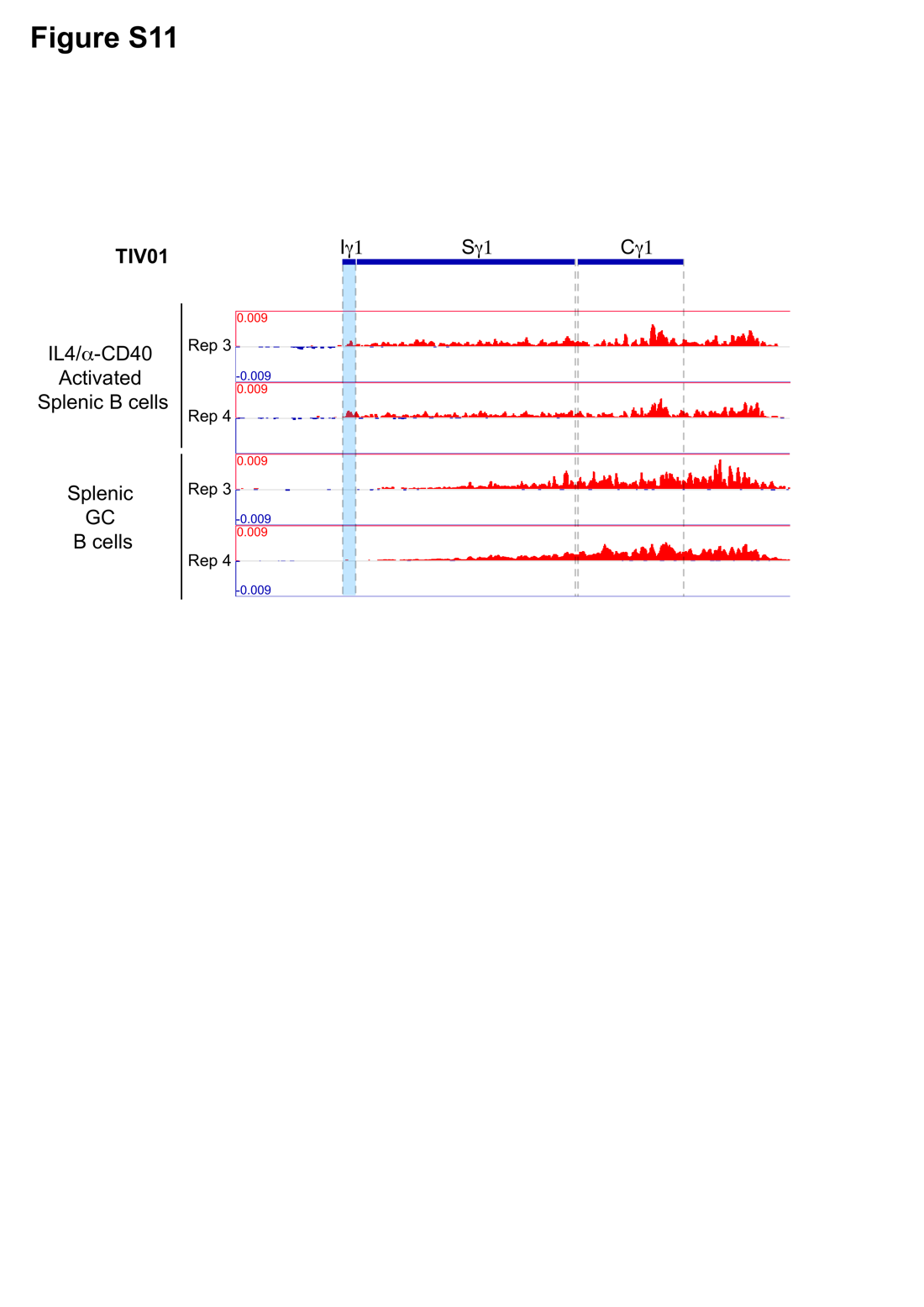

**Fig. S11. Transcription is undetectable at the Iγ1 promoter in GC B cells.** Rapid PRO-seq profiles of nascent transcription across the Iγ1-Sγ1-Cγ1 region in anti-CD40/IL-4-activated splenic B cells and splenic GC B cells from TIV01 chimeras. Activated B cells show an Iγ1 peak (blue shading), whose magnitude varies between replicates (see Fig. 3 legend), that is not detected in GC B cells, indicating Sγ1-Cγ1 transcripts are contributed by IgG1 switched cells. Signals from the VDJ exon to the 3′RR were normalized to percentage to allow comparison across batches, methods, and time points. The transcription profiles from the V(D)J exon to the 3′RR are shown in SI Appendix, Fig. S12.

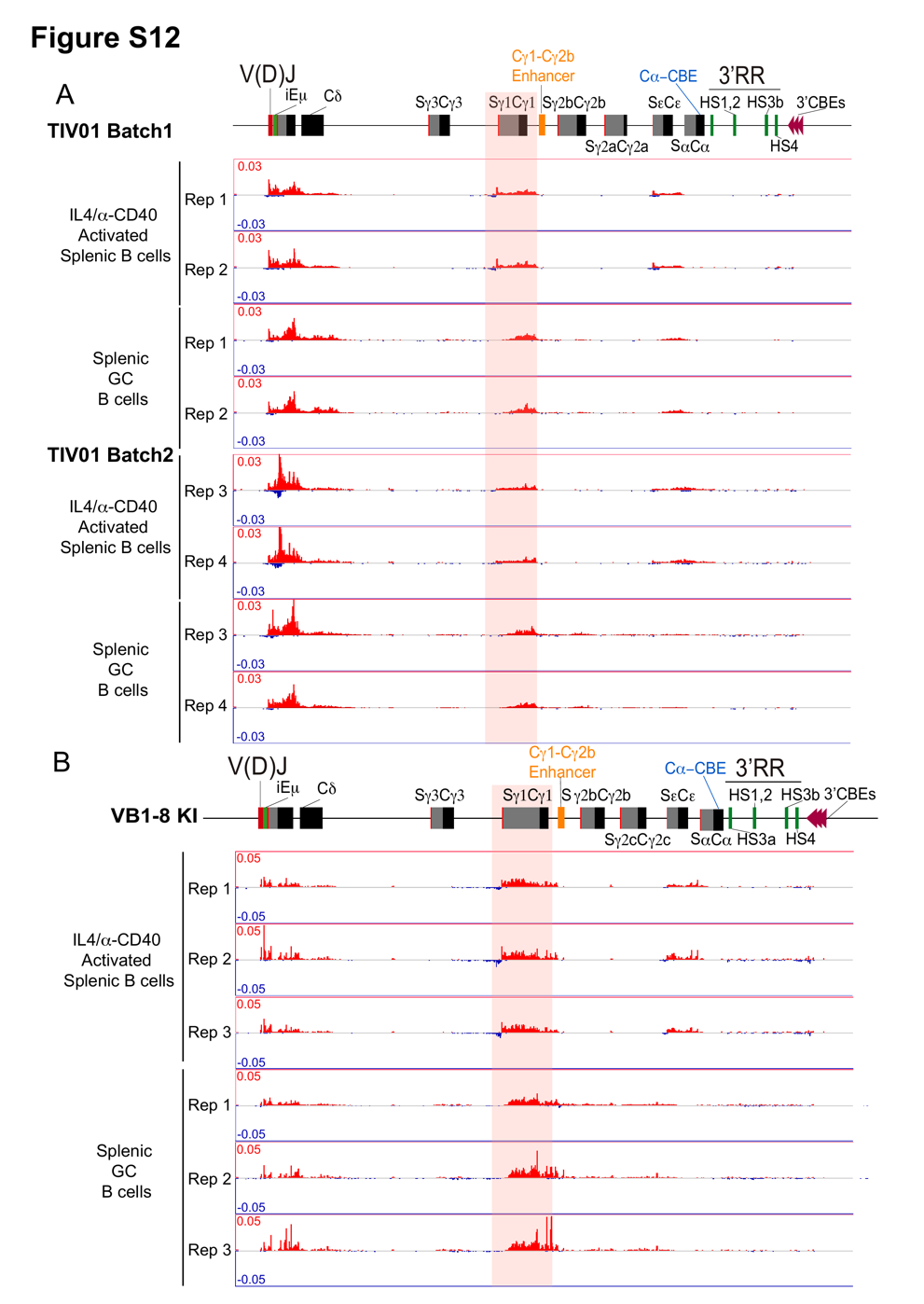

**Fig. S12. Nascent transcription landscapes from the V(D)J exon to the 3′RR region in CSR-activated and GC B cells.** Rapid PRO-seq **(A)** and GRO-seq **(B)** profiles of strand-specific nascent transcription across the V(D)J exon to the 3′RR region in anti-CD40/IL-4-activated splenic B cells and splenic GC B cells from TIV01 mice **(A)** or VB1-8 KI mice **(B)**. In (A), Batch 1 (Reps 1 and 2) and Batch 2 (Reps 3 and 4) are two independent sets of chimeras analyzed in separate experiments; the Iγ1-Sγ1-Cγ1 region of these samples is shown in Fig. 3A (Reps 1 and 2) and Fig. S11 (Reps 3 and 4). Red and blue tracks show transcription on the sense and antisense strands, respectively. The Iγ1–Sγ1–Cγ1 region is shaded in red. Activated B cells show Iε-initiated transcription and corresponding ε-switched transcription across Sε-Cε in all three datasets (TIV01 Batch 1, TIV01 Batch 2, and VB1-8 GRO-seq). In GC B cells, a low level of ε-switched transcription, without a detectable Iε-initiated peak, was observed in TIV01 Reps 3 and 4. Signals from the V(D)J exon to the 3′RR were normalized to percentage to allow comparison across batches, methods, and time points. A schematic of the 129S6/SvEvTac (A) or C57BL/6 (B) *Igh* locus is shown at the top of each panel.

**Table S1. gRNA and primer sequences used in this study.**

| **Name** | **Sequence (5′ to 3′)** | **Application** |
| --- | --- | --- |
| 3′RR deletion gRNA-1 | GGGTCCTGACCTAGTCATTG | CRISPR-Cas9 deletion of the 3′RR |
| 3′RR deletion gRNA-2 | ATTCTGGCCAGGATACCCAC | CRISPR-Cas9 deletion of the 3′RR |
| DSB genotyping gRNA-1 | CGCTCTAGAACTAGTGGATC | DSB-based genotyping assay (Cas9-gRNA) |
| DSB genotyping gRNA-2 | ATGGATGAGTTTCAATGACC | DSB-based genotyping assay (Cas9-gRNA) |
| DSB genotyping primer-1 | ACATGAGATCACAGTTCTCTCTAC | DSB-based genotyping assay (junction PCR) |
| DSB genotyping primer-2 | AGAGCGACAGGAGGGATTGT | DSB-based genotyping assay (junction PCR) |
| VB1-8Pro_Forward | CATGGGATGGAGCTGTATCAT | SHM-seq first round, VB1-8 productive allele |
| VB1-8Pro_Reverse | CAAAGATGTGGAGATAATCTGTCCT | SHM-seq first round, VB1-8 productive allele |
| VB1-8Pas_Forward | ATGGGATGGAGCTGACTCAT | SHM-seq first round, VB1-8 passenger allele |
| VB1-8Pas_Reverse | GGGCTGCAGGAATTCGATA | SHM-seq first round, VB1-8 passenger allele |
| CBJ-01 | CATGGGATGGAGCTGTATCAT | SHM-seq first round, TIV01 productive allele, forward |
| CBJ-02 | AATTGACGCGTACCGTCGAT | SHM-seq first round, TIV01 productive allele, reverse |
| CBJ-03 | ATGGGATGGAGCTGACTCAT | SHM-seq first round, TIV01 passenger allele, forward |
| CBJ-04 | GGATCCATAGATATAGGCGCGA | SHM-seq first round, TIV01 passenger allele, reverse |
| VB1-8_P5 | AATGATACGGCGACCACCGAGATCTACACTCTTTCCCTACACGACGCT | SHM-seq second round (P5) |
| VB1-8_P7 | CAAGCAGAAGACGGCATACGAGATCGGTCTCGGCATTCCTGCTGAACCGCTCTTCCGATCTAAGAGAGAGGTTGTAAGGACTCACC | SHM-seq second round (P7) |
| CBJ-06 | CAAGCAGAAGACGGCATACGAGATCGGTCTCGGCATTCCTGCTGAACCGCTCTTCCGATCTAAGAGAGAGGTTGTAAGGACTCACCT | SHM-seq second round, TIV01 (P7 fusion) |
| CBJ-08 | AATGATACGGCGACCACCGAGATCTACACTCTTTCCCTACACGACGCTAAGAGAGAGGTTGTAAGGACTCACCT | SHM-seq second round, TIV01 (P5 fusion) |
| Barcode primer (consensus) | TACACTCTTTCCCTACACGACGCTCTTCCGATCTNNNNNNCTTTCTCTCCACAGGTGTCCACTCC | SHM-seq second round; NNNNNN = sample-specific barcode |
| V bait Bio-primer | /5Biosg/CTACTGCTGATGGAGCCACC | 3C-HTGTS, V(D)J exon bait, biotinylated LAM-PCR primer |
| V bait Red-primer | TGAGCCCCTTACCTGTAGCT | 3C-HTGTS, V(D)J exon bait, nested primer |
| 3′RR(HS4) bait Bio-primer | /5Biosg/TGCTCCTCACAGTCCATCTG | 3C-HTGTS, 3′RR HS4 bait, biotinylated LAM-PCR primer |
| 3′RR(HS4) bait Red-primer | CCTGTGGAATACACCCAAAGA | 3C-HTGTS, 3′RR HS4 bait, nested primer |

**Table S2. SHM-seq reference sequences. Productive and passenger references differ at two positions within the V(D)J exon (passenger alleles carry in-frame stop codons); sequences are shown 5′ to 3′.**

| **Name** | **Length (bp)** | **Sequence (5′ to 3′)** |
| --- | --- | --- |
| VB1-8 productive allele | 395 | CTTTCTCTCCACAGGTGTCCACTCCCAGGTCCAACTGCAGCAGCCTGGGGCTGAGCTTGTGAAGCCTGGGGCTTCAGTGAAGCTGTCCTGCAAGGCTTCTGGCTACACCTTCACCAGCTACTGGATGCACTGGGTGAAGCAGAGGCCTGGACGAGGCCTTGAGTGGATTGGAAGGATTGATCCTAATAGTGGTGGTACTAAGTACAATGAGAAGTTCAAGAGCAAGGCCACACTGACTGTAGACAAACCCTCCAGCACAGCCTACATGCAGCTCAGCAGCCTGACATCTGAGGACTCTGCGGTCTATTATTGCGCAAGATACGATTACTACGGTAGTAGCTACTTTGACTACTGGGGCCAAGGCACCACTCTCACAGTCTCCTCAGGTGAGTCCT |
| VB1-8 passenger allele | 395 | CTTTCTCTCCACAGGTGTCCACTCCCAGGTCCAACTGTAGTAGCCTGGGGCTGAGCTTGTGAAGCCTGGGGCTTCAGTGAAGCTGTCCTGCAAGGCTTCTGGCTACACCTTCACCAGCTACTGGATGCACTGGGTGAAGCAGAGGCCTGGACGAGGCCTTGAGTGGATTGGAAGGATTGATCCTAATAGTGGTGGTACTAAGTACAATGAGAAGTTCAAGAGCAAGGCCACACTGACTGTAGACAAACCCTCCAGCACAGCCTACATGCAGCTCAGCAGCCTGACATCTGAGGACTCTGCGGTCTATTATTGCGCAAGATACGATTACTACGGTAGTAGCTACTTTGACTACTGGGGCCAAGGCACCACTCTCACAGTCTCCTCAGGTGAGTCCT |
| TIV01 productive allele | 394 | ACTCCCAGGTGCAGCTGCAGGAGTCGGGCCCAGGACTGGTGAAGCCTTCGGGGACCCTGTCCCTCACCTGCGCTGTCTCTGGTGGCTCCATCAGCAGTAGTAACTGGTGGAGTTGGGTCCGCCAGCCCCCAGGGAAGGGGCTGGAGTGGATTGGGGAAATCTATCATAGTGGGAGCACCAACTACAACCCGTCCCTCAAGAGTCGAGTCACCATATCAGTAGACAAGTCCAAGAACCAGTTCTCCCTGAAGCTGAGCTCTGTGACCGCCGCGGACACGGCCGTGTATTACTGTGCGAGAGCCCCCCCTTATTGTAGTAGTACCAGCTGCCCCGATGATTACTACTACTACTACATGGACGTCTGGGGCAAAGGGACCACGGTCACCGTCTCCTC |
| TIV01 passenger allele | 394 | ACTCCCAGGTGCAGCTGTAGTAGTCGGGCCCAGGACTGGTGAAGCCTTCGGGGACCCTGTCCCTCACCTGCGCTGTCTCTGGTGGCTCCATCAGCAGTAGTAACTGGTGGAGTTGGGTCCGCCAGCCCCCAGGGAAGGGGCTGGAGTGGATTGGGGAAATCTATCATAGTGGGAGCACCAACTACAACCCGTCCCTCAAGAGTCGAGTCACCATATCAGTAGACAAGTCCAAGAACCAGTTCTCCCTGAAGCTGAGCTCTGTGACCGCCGCGGACACGGCCGTGTATTACTGTGCGAGAGCCCCCCCTTATTGTAGTAGTACCAGCTGCCCCGATGATTACTACTACTACTACATGGACGTCTGGGGCAAAGGGACCACGGTCACCGTCTCCTC |
